# Allosteric modulation of *Arabidopsis thaliana* CINV1 invertase by its phosphorylatable flanking regions and 14-3-3 binding

**DOI:** 10.64898/2026.12.15.774274

**Authors:** Maxim K. Volkov, Ilya A. Sedlov, Alexey V. Vlasov, Nikolai N. Sluchanko

**Affiliations:** A.N. Bach Institute of Biochemistry, Federal Research Center of Biotechnology of the Russian Academy of Sciences, 119071 Moscow, Russia; Moscow Center for Advanced Studies, Kulakova Str. 20, 123592 Moscow, Russia; M.V. Lomonosov Moscow State University, School of Biology, Department of biochemistry, 119991 Moscow, Russia

**Author notes:** ^a^equal contribution (Maxim K. Volkov, Ilya A. Sedlov).

**Keywords:** invertase activity, intrinsically disordered protein regions, phosphorylation, entropic bristle

## Abstract

Plant invertases split the primary transport sugar, sucrose, into hexoses, thereby controlling carbon partitioning and sink strength. However, structure-activity relationships and regulation of plant invertases remain poorly understood. Here, we present a comprehensive characterization of the major cytosolic invertase, CINV1, from *Arabidopsis thaliana* by thermal-shift and activity assays, SEC-MALS and SAXS-based structural modeling. We find that recombinant CINV1 forms a thermostable 380-kDa hexamer with a pronounced biphasic kinetic profile. In this assembly, non-conserved and flexible ∼85-residue N- and 20-residue C-terminal flanking regions strongly suppress catalytic activity, likely by forming an entropic bristle that restricts accessibility of the active sites located within the highly conserved hexameric core, rather than by specific autoinhibitory binding *in-cis*. Consistent with this, CINV1 isolated from *A. thaliana* roots revealed the naked core hexamer with an order-of-magnitude higher activity, while controlled cleavage of the termini *in vitro* increased activity 3-fold. Finally, phosphorylation of the flanking regions by CPK3 and subsequent 14-3-3 protein binding stimulated CINV1 activity 2-fold and 12-fold, respectively. Collectively, these findings establish a mechanistic framework for allosteric invertase regulation by phosphorylation and 14-3-3 binding in high plants.

## Introduction

In plants, sucrose is the main transport sugar, which is produced in photosynthetic organs, leaves and stems, and then transported to sink organs and tissues, such as roots, meristems, and flowers. In the sink organs, sucrose is broken down to glucose and fructose, providing energy and carbon skeletons for metabolic processes [1]. Sucrose can be cleaved by sucrose synthases and invertases, with the latter providing a major impact on plant growth [2].

Plant invertases are classified into two major groups regarding their pH optimum: acidic invertases with optimum at pH 4-6 and alkaline/neutral invertases operating at pH 7-9 [3,4]. Acidic invertases, located in the cell wall and in the vacuole, are β-fructofuranosidases belonging to the GH32 family of glucoside hydrolases [4]. Phylogenetically and catalytically distinct alkaline/neutral (A/N) invertases belong to another glucoside hydrolase family, GH100, and are exclusively specific for hydrolyzing sucrose and reside in the cytoplasm [3,5]. Presumably, plants have captured the ancestral A/N invertase gene from cyanobacteria via gene transfer during endosymbiosis [6]. In the course of evolution, A/N invertases were divided into two clades. Invertases of the β-clade are located in the cytosol (<u>C</u>ytosolic <u>INV</u>ertases, CINVs), whereas evolutionary recent invertases from the α-clade are localized to mitochondria and chloroplasts [3,4,6]. In *Arabidopsis thaliana* nine paralogous genes are known: four A/N invertases are in the α-clade and five are from β-clade [6,7].

Structural studies on A/N invertases indicate that they are oligomers. Two cyanobacterial invertases, InvA and InvB from *Anabaena* sp., are respectively hexamer and dimer both in the crystal and in solution [8,9]. The single known crystal structure of a plant A/N invertase belongs to *A. thaliana* CINV1, which shows two hexamers in the asymmetric unit, arranged as three dimers each, with a large intradimer area and a small interdimer area [10]. Structural information on the extended N- and C-flanking termini, which are specific for plants and comprise approximately 18% of the polypeptide length, is absent [10]. A recent study indicated that these N- and C-termini may be involved in the negative regulation of A/N invertase activity [11]. However, the lack of structural data and of detailed studies on the protein properties in solution has resulted in poor understanding of how the flanking termini regulate the catalytic core.

It is known that CINV1 is phosphorylated by calcium-dependent protein kinases, CPK3 and CPK21 [12]. This phosphorylation occurs in C-terminus and creates a docking site for 14-3-3 proteins [12]. 14-3-3 are regulatory proteins, which comprise a protein family widespread in eukaryotes including plants. 14-3-3 themselves do not have catalytic activity, instead they bind to phosphorylated target proteins and modulate their functions [13–16]. Phosphorylation of CINV1 and consequent 14-3-3 binding lead to enzyme activation, however, contributions of these factors and mechanistic basis of CINV1 activation remains unknown.

Here, we combined structural and kinetics analysis in solution to distinguish the contributions of the catalytic core and its flanking regions to regulation of CINV1 from *A. thaliana*. The recovery of shortened forms of CINV1 from plant roots prompted us to compare full-length recombinant CINV1 with its proteolytically truncated model. Full-length, truncated, and CPK3-phosphorylated enzymes were hexameric in solution. In the context of enzyme activity purified and recombinant *A. thaliana* CINV1 exhibits biphasic sucrose kinetics and retains this behavior after either terminal truncation or phosphorylation. Small-angle X-ray scattering (SAXS) and ensemble modeling indicate that the unstructured termini sample a range of conformations around the core. Our data suggest that these flexible regions collectively form an entropic bristle that limits substrate access without requiring stable occupancy of the active sites. In our assays, phosphorylated CINV1 bound to 14-3-3 regulatory proteins was substantially more active than the truncated core, suggesting that relief of terminal autoinhibition alone cannot fully explain enzyme activation.

## Results

### Native plant CINV1 is a hexameric protein with tissue-specific expression

Among the five paralogs of cytosolic A/N invertases in *A. thaliana* (Fig. 1A, Fig. S1) the most abundant is CINV1, although it is generally a rather low-abundant enzyme (Fig. 1B). Considering its relatively high abundance in *A. thaliana* roots, we focused on isolating native CINV1 from these organs. To obtain sufficient quantities of clean and intact roots, we grew *A. thaliana* plants in a hydroponic system (Fig. 1C). We developed a pipeline for purification of native CINV1 (nCINV1) (Fig. 1D) and monitored specific A/N invertase activity during purification. Since CINV1 has reportedly been observed as a phosphoprotein [12,17], we implemented dephosphorylation with an unspecific λ-phosphatase as a final purification step to reduce sample heterogeneity. After ammonium sulfate fractionation, a crude A/N invertase-containing fraction was purified by anion exchange chromatography (AEC) (Fig. 1E), where A/N activity eluted as a single peak. Fractions with enzyme activity were pooled and further resolved by size-exclusion chromatography (SEC), where the A/N activity exhibited a single symmetrical peak (Fig. 1F). According to column calibration using protein standards, this peak corresponded to an apparent molecular weight (MW) of 315.3 kDa (Fig. S1). The final preparation gave distinct bands on SDS-PAGE, two of them were confirmed as CINV1 by MALDI-MS (17 unique peptides, 41% sequence coverage) (Fig. 1G, Fig. S1). Notably, nCINV1 migrated on the gel as two closely located bands with apparent MWs of 50.5 and 51.8 kDa. Since the full-length native CINV1 is a 62.8 kDa protein, the observed MWs indicated possible proteolytic processing of the native protein with a loss of 11-12 kDa, despite the use of serine, cysteine, and metalloprotease inhibitors throughout the purification process. Alternative splicing seemed an unlikely reason, as 94% of known mRNA isoforms contain the full-length CINV1 open reading frame (ORF), whereas other ∼6% possibly encode N-terminally truncated proteins of ∼47 and ∼24 kDa, which is substantially smaller than the nCINV1 size (iTRAVA database https://t2e.online/splicing_database/) (Fig. S1). Nevertheless, taking into account the native MW of 315.3 kDa, the oligomeric state of nCINV1 is most probably hexameric, i.e. 315/51 ≈ 6. Due to co-purifying protein contaminants, the final nCINV1 preparation was only 20% pure, according to gel densitometry analysis. Given the relatively high content of impurities at this point we could not exclude the presence of other invertases or their active fragments in the final nCINV1 preparation, hence we estimated A/N invertase activity normalized to the total protein content as 7.2 μmol sucrose/min per mg protein (Fig. 1H). Notably, extrapolation of specific activity to electrophoretically pure nCINV1 yielded 37.5 μmol sucrose/min per mg. Estimation of a mass yield of purified nCINV1 gave as low as 2.7 μg per 1 g of *A. thaliana* roots, which accounts for 563 ppm among proteins from *A. thaliana* roots, a value twice as large that shown in Fig. 1B. For calculations, protein content in *A. thaliana* roots was taken as 4.7 mg per 1 g of wet weight [18], an average MW of *A. thaliana* proteins was 50 kDa as approximated earlier [19]. One of the key functional characteristics of an enzyme is the dependence of reaction velocity on substrate concentration, i.e., the v([S]) curve. We obtained this curve over a sucrose concentration range of 0–800 mM; however, we were unable to obtain a satisfactory fit of the entire dataset with the Michaelis–Menten equation, because of the quasi-linear region at >80 mM sucrose concentrations (Fig. 1I). Hence we approximated only the velocities at sucrose concentrations <80 mM and obtained *K*_m_ of 7.0 mM.

**Fig. 1.**
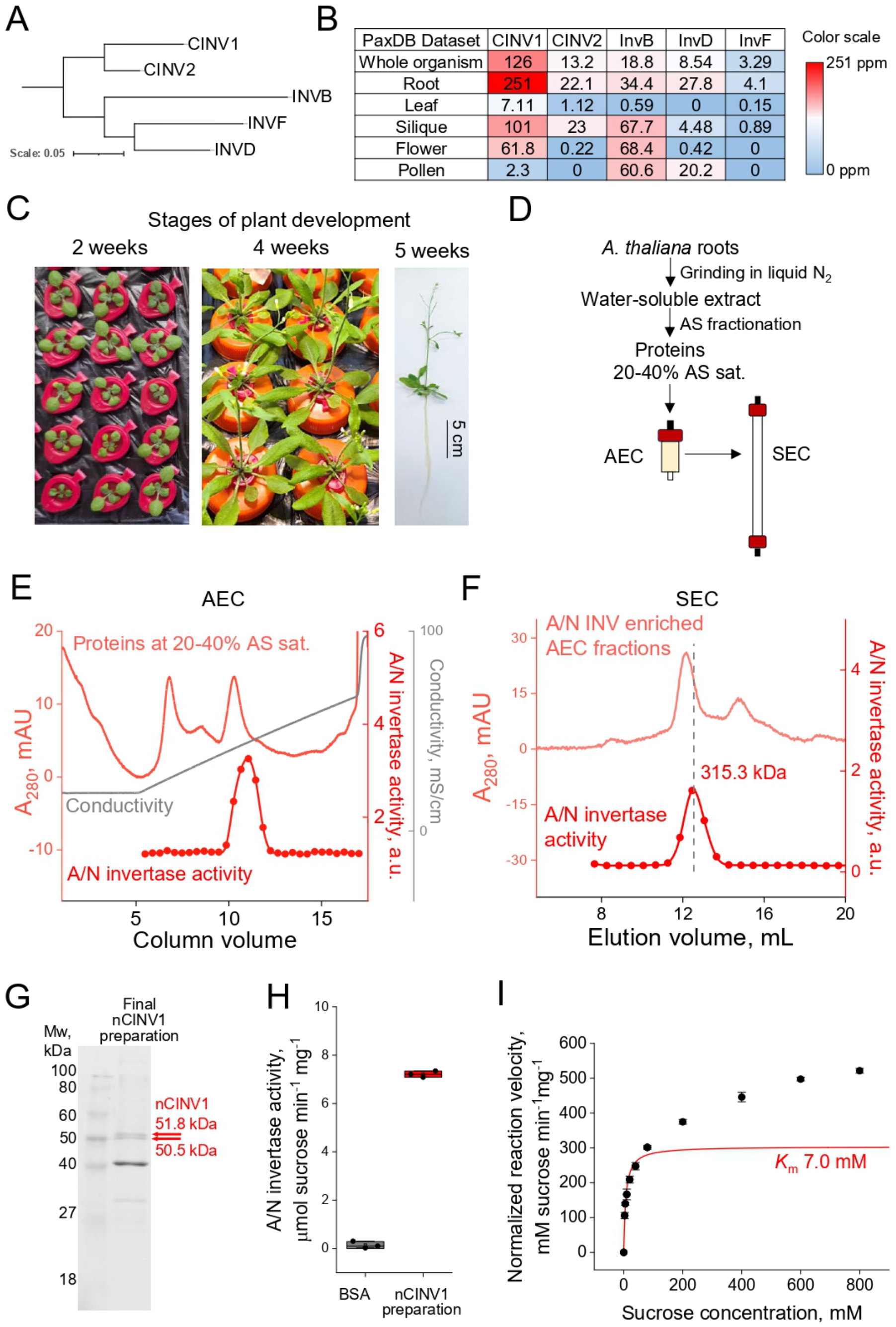
Isolation of active hexameric CINV1 from *A. thaliana* roots. **A**. Phylogenetic tree of five *A. thaliana* invertases. Scale indicates amino acid substitutions per site. **B**. Abundance of the five invertases in distinct organs according to PaxDB [20]. **C**. *A. thaliana* plants grown in the hydroponic laboratory system. **D**. Purification scheme for native CINV1. AS, ammonium sulfate; AEC, anion-exchange chromatography; SEC, size-exclusion chromatography. CINV1 purification was followed by invertase activity expressed in arbitrary units (a.u.). **E**. AEC profile. **F**. SEC profile. **G**. SDS-PAGE analysis of the final nCINV1 preparation. Positions of nCINV1 protein are indicated by arrows. **H**. Invertase activity for nCINV1 relative to bovine serum albumin (BSA). Box plot shows mean ± SD (*n*=3), the line represents the median. **I**. Kinetics of invertase activity of nCINV1 preparation in Michaelis-Menten coordinates showing deviation from hyperbolic behavior and estimation of *K*_m_ for sucrose in low-millimolar range. Data represent mean ± SD (n=3).

Given the low yield, impurities, and proteolytic processing of CINV1 isolated *ex vivo*, we next switched to the *E. coli* expression system that enabled to obtain milligram quantities of full-length pure protein for its downstream characterization by enzymatic, biochemical, and structural methods.

### Obtaining CINV1 heterologously expressed in E. coli

In order to obtain *A. thaliana* CINV1 in *E. coli*, we first attempted to reproduce a reported purification strategy using SUMO (Small Ubiquitin-like MOdifier) as a fusion protein [10]. However, small-scale purifications showed that in our hands most of the protein was insoluble (Fig. S2). To optimize expression and purification of CINV1, we designed additional molecular constructs with specific protease-cleavable His_6_-tags for affinity purification by IMAC, whereas the SUMO-fusion was used for comparison (Fig. 2A). Besides the His_6_-tag, three constructs were thus equipped with the following N-terminally fused partner proteins known to increase solubility, stability and yield of the target protein in bacterial cells: SUMO, MBP (Maltose-Binding Protein), and a recently reported expression and solubility enhancer CBM66 (Carbohydrate-Binding Module family 66) [21]. A baseline expression and purification of CINV1 was assessed using a construct with a sole N-terminal His_6_-tag followed by a thrombin site. We expressed all four constructs in parallel in *E. coli* at small scale, purified them by IMAC, and assayed for invertase specific activity. Lack of background invertase activity in *E. coli* BL21(DE3) cells allowed us to assign all detectable activity exclusively to the heterologously expressed enzyme (Fig. 2B).

**Fig. 2.**
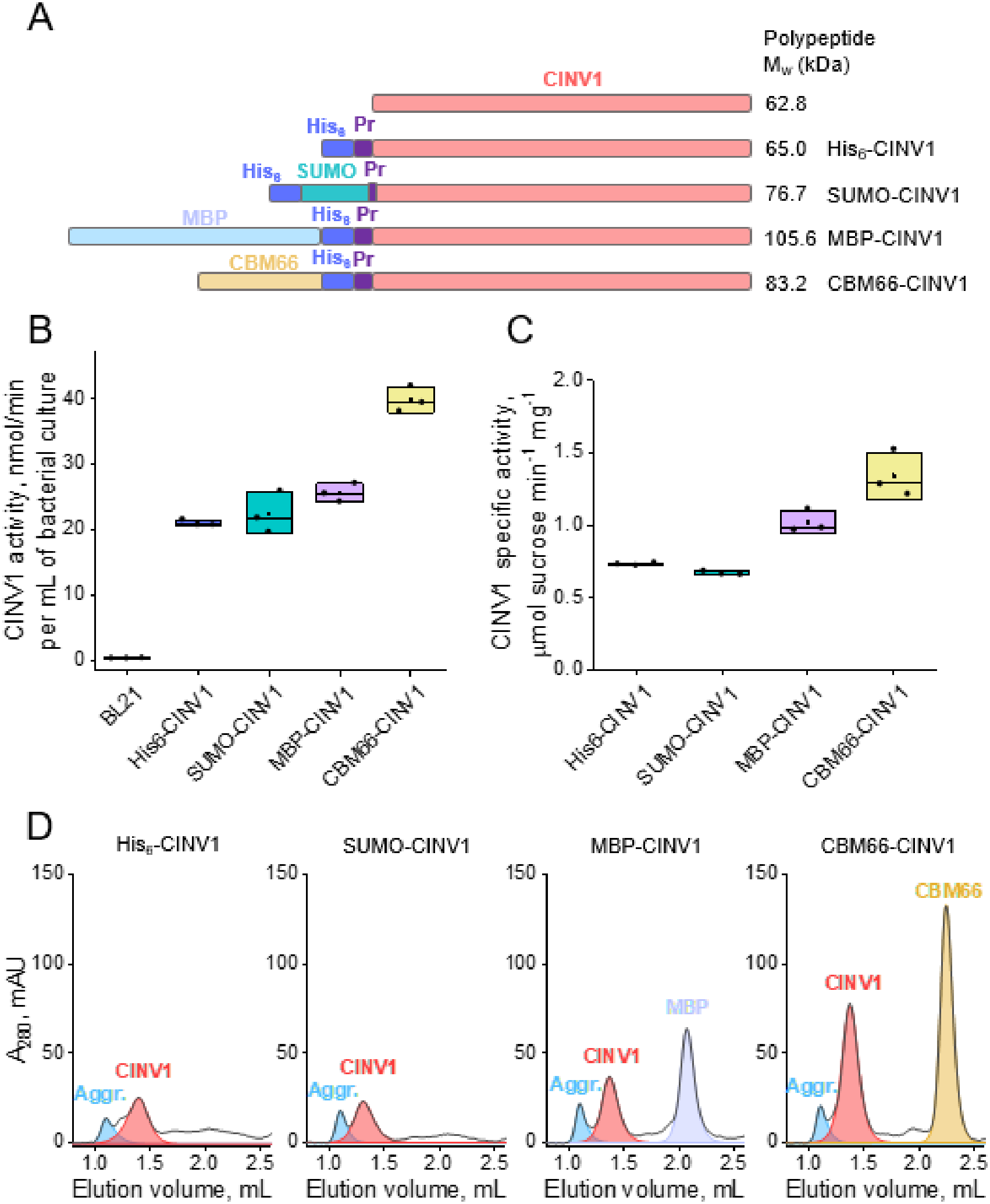
Obtaining CINV1 expressed in *E. coli* using various fusion constructs. **A**. Schematic representation of the constructs designed. **B**. Comparison of invertase activity of rCINV1 with different tags in bacterial cell lysate. **C**. Comparison of specific invertase activity of rCINV1 after affinity purification. Box plots on panels B and C show mean ± SD (*n*=3), the line represents the median. **D**. The yield of rCINV1 after cleavage of the tags as assessed by SEC. An identical aliquot was applied on the SEC column for each construct.

The highest CINV1 specific activity was found in the CBM66-CINV1 construct both in bacterial cells (Fig. 2B) and in the fractions purified by IMAC (Fig. 2C). To compare the yields of soluble CINV1, we cleaved off the tags (Fig. S2) and analyzed clarified samples by SEC (Fig. 2D). The largest CINV1 peak and the highest relative quantity of the recombinant protein analyzed by SDS-PAGE was detected in the CBM66-CINV1 preparation (Fig. 2D, Fig. S2). Thus, under conditions tested, expression of CBM66-CINV1 construct gave the largest relative amount of active and soluble enzyme. Having found CBM66 as the optimal fusion partner, we proceeded with large-scale production of recombinant CINV1 (Fig. S2).

### Characterization of functional recombinant CINV1

The optimized recombinant CINV1 purification pipeline consisted of three steps: IMAC, tag removal by 3C protease, and anion-exchange chromatography (AEC) (Fig. 3A). The latter step was added to separate the correctly folded CINV1 from a fraction tightly bound to bacterial chaperones, because neither subtractive IMAC nor SEC were able to achieve this. Recombinant CINV1 (rCINV1) eluted as a major peak, separated from contaminants and chaperones (Fig. 3B). The yield of pure protein was ∼10 mg from 1L of *E. coli* culture. We analyzed rCINV1 by MALDI-MS and obtained coverage for both N- and C-termini, indicating intactness of the full-length protein (Fig. S3). Despite a number of works on biochemical properties of CINV1 [10–12,22], many properties of plant invertases in solution have not been studied.

**Fig. 3.**
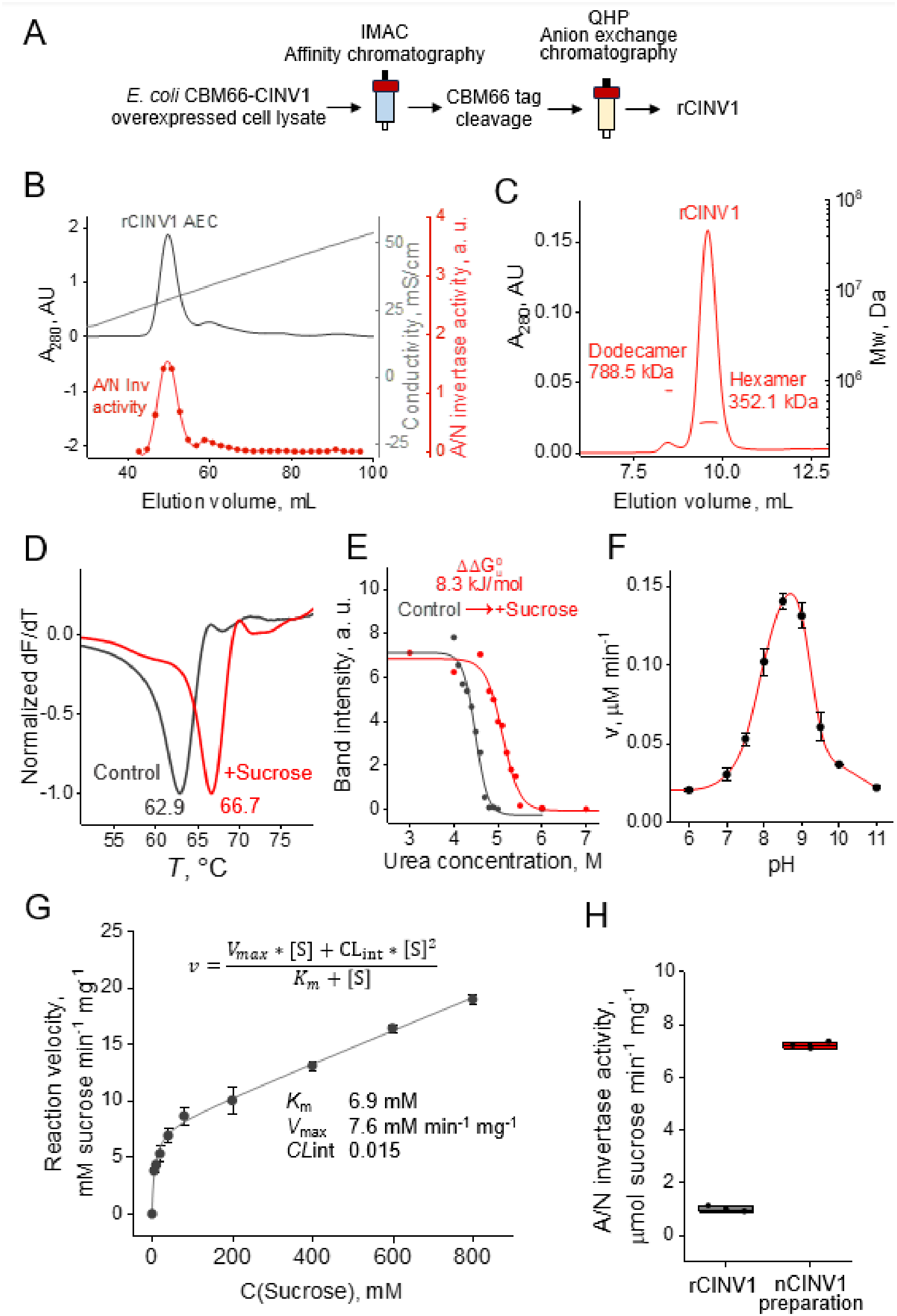
Recombinant CINV1 is a thermostable, hexameric, and active invertase with alkaline pH optimum. **A**. Purification scheme. **B**. AEC profile followed by absorbance at 280 nm and CINV1 activity. **C**. SEC-MALS profile of rCINV1 revealing the major hexameric and minor dodecameric forms. **D**. Thermal shift assay for rCINV1 in the absence or in the presence of 100 mM sucrose. **E**. Stability of rCINV1 to urea-induced unfolding as determined by native-PAGE in the presence of increasing amounts of urea and densitometry. **F.** The pH optimum of rCINV1. **G**. Kinetics of rCINV1 catalyzed sucrose hydrolysis in Michaelis-Menten coordinates. Data represent mean ± SD (*n*=3). The equation used for fitting is shown, along with the parameters determined upon the fitting. **H**. Comparison of the invertase activity of native and recombinant CINV1. Box plot shows mean ± SD (*n*=3), the median is represented by the central line.

We analyzed the oligomeric state of rCINV1 by SEC-MALS (Fig. 3C). Absolute molecular mass in the major peak was 352.1 kDa, indicating that it is hexameric: 352.1/63.1 ≈ 6. We also observed a minor peak corresponding to dodecamer (788.5/63.1 ≈ 12) (Fig. 3C). Using SEC we showed that rCINV1 stays hexameric even upon gradual dilution down to protein concentration of 1.1 μM (Fig. S3). Assuming intracellular total protein concentration of 3 mM [23], CINV1 concentration in root cells is around 0.8 μM according to proteomics data (Fig. 1B), indicating that the hexameric state is physiological for CINV1 *in vivo*. Interestingly, in order to purify a natively folded hexameric protein, it proved necessary to add reducing agents (β-mercaptoethanol and dithiothreitol) to all solutions throughout purification. If these reducing agents were not added, the protein eluted from IEC as multiple fractions, tended to form high-order oligomers (“multimers”) with an overall enhanced activity compared to the fully reduced enzyme, which was more homogenous and monodisperse (Fig. S4). Given the reducing environment of the cytosol, we suggest that this latter monodisperse state represents the native state of CINV1.

Next, we found that rCINV1 exhibits cooperative thermal transition and relatively high *T*_m_ of 62.9 °C, whereas sucrose further increases CINV1 thermal stability by ∼4 °C (Fig. 3D). Such thermodynamic stabilization of rCINV1 by sucrose binding could be related to a drop in free energy of 8.5 kJ/mol as determined by denaturation in stepwise increasing urea concentrations upon native gel-electrophoresis (Fig. 3E, Fig. S3) [24,25]. Intriguingly, we found that another disaccharide maltose binds to and stabilizes CINV1, and its stabilization effect is nearly the same as for sucrose (Fig. S5). Modelling with AlphaFold3 [26] suggests that maltose is able to occupy the active center (Fig. S5). However, it has been shown that CINV1 does not hydrolyze maltose [22]. We therefore hypothesized that maltose, occupying the active center, could possibly act as a competitive inhibitor for CINV1. Indeed, increasing concentrations of maltose resulted in reduction of the enzyme velocity, reaching a substantial ∼4-fold decrease at equal maltose:sucrose ratio (Fig. S5). This observation may have a physiological importance in photosynthetically-active plant cells at night, when the assimilatory starch is broken down into maltose and the latter is transported in the cytosol to synthesize sucrose [27,28].

Optimal pH for rCINV1-catalyzed reaction was determined as 8.5 (Fig. 3F), optimal temperature as 30 °C (Fig. S3), which is consistent with previous studies on CINV1 [11,12] and other plant and cyanobacterial A/N invertases [3]. Collectively, the presence of specific A/N activity, the ability to bind sucrose, and the hexameric assembly indicated that CINV1 enzyme is correctly folded in bacterial cells.

Concerning CINV1 kinetic properties, we found that in physiological sucrose concentrations (lower than 80 mM) the enzyme obeys the Michaelis-Menten curve with *K*_m_ value less than 10 mM. However, increasing sucrose concentrations revealed the unsaturable linear component, analogous to nCINV1 (Fig. 3G). The obtained v([S]) curve demonstrated atypical, non-Michaelis-Menten behavior. The presence of the second, quasi-linear phase is indicative for a biphasic model of catalysis (Fig. 3G) [29,30]. Notably, we observed the biphasic behavior independently in direct and coupled enzyme assays (Fig. S6) and it could not be explained by unrelated proteinaceous impurities, given the very high purity of the preparation on SDS-PAGE and SEC. We additionally validated our kinetic measurement assay on a standard yeast acetic invertase preparation, which obeyed a standard Michaelis-Menten kinetics with substrate inhibition and exhibited *K*_m_ and *K*_i_ values similar to those reported previously [31] (Fig. S6). Regardless of the setting, saturation of CINV1 could not be reached at sucrose concentrations in a physiologically relevant range of 0-800 mM. Under high, non-physiological sucrose concentrations of 1200-1800 mM we observed substrate inhibition (Fig. S7). Nevertheless, fitting the data with the biphasic model equation (see inset in Fig. 3D) [30] resulted in *K*_m_ of 6.9 mM (Table 1), which is meaningful given the physiological sucrose concentrations in the plant cell cytosol (8-50 mM) [32,33]. The biphasic equation fitted well the nCINV1 kinetic data (Fig. S8), yielding *K*_m_ of 8.0 mM, which is close to the corresponding value of the recombinant enzyme (Table 1).

**Table 1.** The kinetic parameters of CINV1 preparations obtained in current study.

| **Preparation** | **Kinetic model** | ***K*<sub>m</sub>, mM** | ***V*<sub>max</sub>, mM min<sup>-1</sup> mg<sup>-1</sup>** | ***CL*int, min<sup>-1</sup> mg<sup>-1</sup><br>(slope parameter)<br>According to [30]** |
|---|---|---|---|---|
| rCINV1 | Biphasic | 6.9 ± 1.4 | 7.6 ± 0.4 | 0.015 ± 0.001 |
| rCINV1tr | Biphasic | 4.5 ± 1.1 | 16.4 ± 1.0 | 0.057 ± 0.002 |
| Phospho-rCINV1 | Biphasic | 4.0 ± 0.8 | 9.9 ± 0.5 | 0.039 ± 0.001 |
| nCINV1 | Biphasic | 8.0 ± 1.7 | 60.2 ± 3.7 | 0.057 ± 0.007 |

Alternatively, we applied a more general two-hyperbola (‘two-site’ or ‘two-enzyme’) model to fit our kinetic data. Although the fit scores were better, the errors associated with the determination of large *K*_m2_ and *V*_max2_ values were substantial (Fig. S7). Notably, we found that substitution of K^+^ to Na^+^ in our assay changed the curve by decreasing *K*_m2_ and *V*_max2_ so that it could be fitted with the two-hyperbola model more accurately, however regardless of the ratio of these ions, we always observed a biphasic curve (Fig. S7). Due to the substrate inhibition and limited solubility of sucrose in the molar range, we could not measure reaction velocities at substrate concentrations above 1000 mM, which would be required to correctly estimate *K*_m2_ and *V*_max2_. Consequently, we were unable to confidently determine the absolute values of *K*_m2_ and *V*_max2_ and therefore restricted our analysis to reporting the values of the *CL*int parameter [30]. *CL*int corresponds to the non-saturable part of the kinetic curve, representing the “intrinsic clearance” of the low-affinity phase of enzyme catalysis. In the equations derived for a biphasic model, *CL*int equals *V*_max2_/*K*_m2_ [30,34].

Comparing the recombinant enzyme with the *ex vivo* isolated counterpart, we found that nCINV1 preparation exhibits at least ∼7 times higher activity (Fig. 3H). We cannot exclude the possibility that this difference arises from eukaryote-specific posttranslational modifications of nCINV1 or impurities in its preparation that may act as endogenous activators. Nevertheless, nCINV1 is substantially shorter than the full-length enzyme due to proteolytic processing, which may account for the observed discrepancy in activity. Consequently, we mimicked processing observed in nCINV1 by using controlled proteolysis of rCINV1 *in vitro*.

### Removal of the disordered N- and C-termini increases rCINV1 activity

CINV1 monomer contains a highly conserved core (∼51 kDa) flanked by substantially less conserved N- and C-termini (Fig. 4A). These termini are predicted to be intrinsically disordered by two alternative recently developed algorithms: transformer architecture based AIUPred2 [35] and protein language model DR-BERT [36] (Fig. 4A). Therefore, the termini are particularly sensitive to proteases. nCINV1 MW is ∼51 kDa according to SDS-PAGE, suggesting that its processing involved the terminus(ini), while preserving the core intact. Therefore, we selected limited trypsinolysis as a proxy of nCINV1 processing to obtain a truncated recombinant CINV1 for in-depth characterization. First, we digested rCINV1 with trypsin at different substrate/protease ratios and times and found optimal conditions to obtain truncated rCINV1 (rCINV1tr) at scale (Fig. 4B, Fig. S9). Very similar results were obtained by rCINV1 treatment with chymotrypsin (Fig. S9), but only those for trypsin are presented and analyzed below. rCINV1tr polypeptide had both N- and C-termini proteolyzed as confirmed by MALDI (Fig. S9), leaving a protein core of 52.6 kDa.

**Fig. 4.**
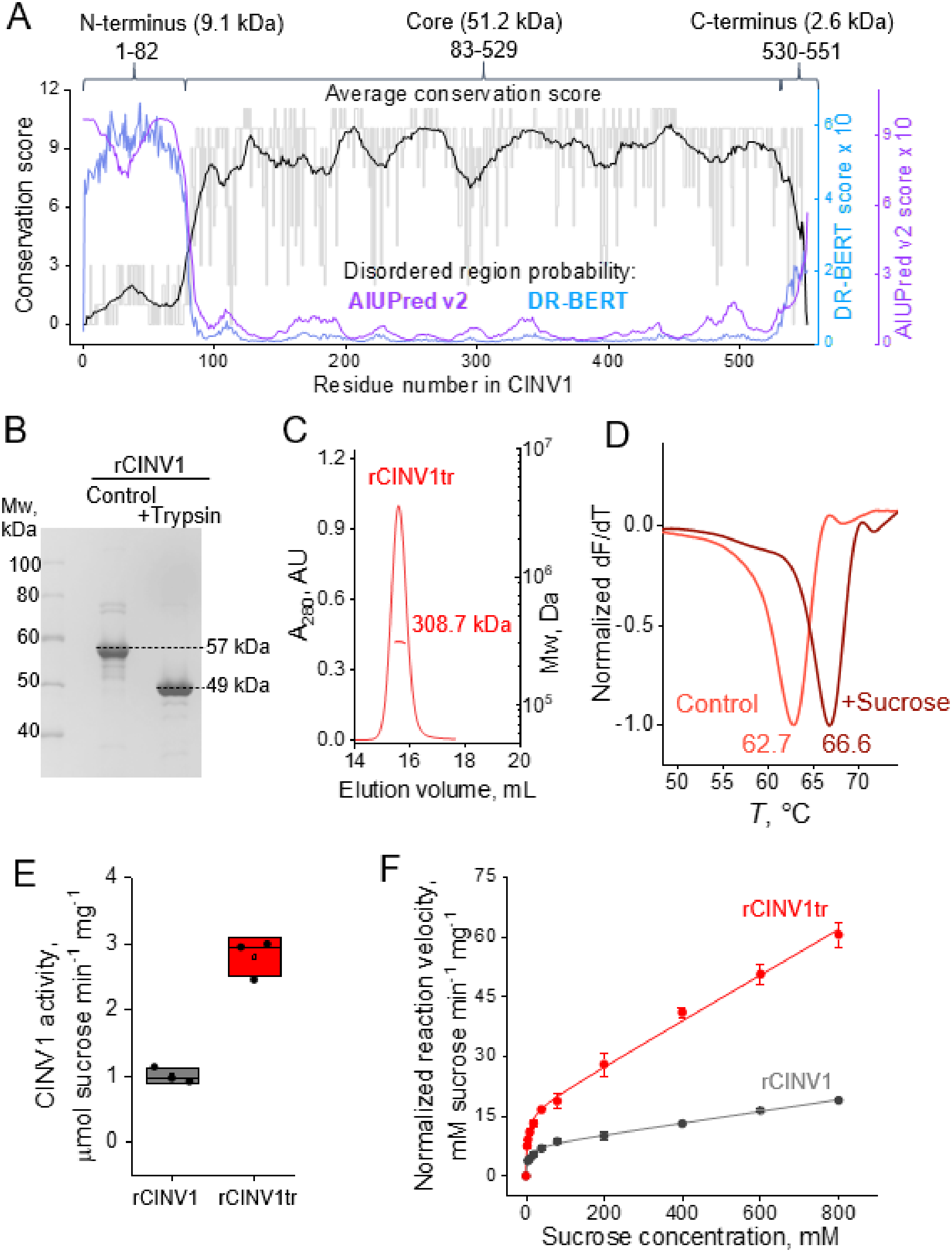
Removal of disordered flanking termini by limited proteolysis increases recombinant CINV1 activity. **A.** Conservation and disorder analysis of the CINV1 protein sequence. Conservation scores [37] were exported from Jalview [38] as a result of a multiple sequence alignment, which was obtained by aligning 1000 cytosolic invertase sequences from flowering plants from the GenBank database by MAFFT [39]. **B.** SDS-PAGE analysis of the full-length rCINV1 compared to rCINV1tr, obtained by limited proteolysis with trypsin. Note a ∼8 kDa smaller molecular mass of rCINV1tr. **C.** SEC-MALS analysis of rCINV1tr preparation, indicating absolute molecular weight ∼308.7 kDa. **D.** Thermal shift assay for rCINV1tr in the absence or in the presence of 100 mM sucrose. **E.** Comparison of specific activities of rCINV1 and rCINV1tr. Box plot shows mean ± SD (*n*=3), the median is represented by the central line. **F.** The kinetics of rCINV1tr catalyzed sucrose hydrolysis compared with rCINV1. The curves were fitted with the biphasic model. Data represent mean ± SD (*n*=3).

rCINV1tr forms a single monodisperse peak on SEC-MALS with absolute molecular mass of 308.7 kDa, indicating that hexameric state is preserved after limited proteolysis (308.7/52.6 ≈ 6) (Fig. 4C). As for intact rCINV1, sucrose stabilizes rCINV1tr by increasing *T*_m_ for ∼4 °C (from 62.7 °C to 66.6 °C), confirming that specific substrate binding is preserved (Fig. S9). Notably, thermal stability of intact rCINV1 and rCINV1tr was nearly the same regardless of the presence of sucrose, i.e. 62.9 °C and 62.7 °C in its absence and 66.7 °C and 66.6 °C in its presence for the two protein forms, respectively.

rCINV1tr is enzymatically active and its activity is ∼3 times higher than that of rCINV1 (Fig. 4D). Like full-length rCINV1, rCINV1tr obeyed the biphasic kinetics model (Fig. 4E). Compared to the full-length enzyme, rCINV1tr has an increased *CL*int parameter and *V*_max_ and slightly decreased *K*_m_ values, which results in an overall upshifted v([S]) dependency (Table 1).

Therefore, we conclude that N- and C-termini strongly suppress CINV1 activity. The only available crystal structure of CINV1 (PDB: 6TTJ [10]) has a moderate resolution of 3.4 Å and no data to mechanistically explain the effect of the termini on enzyme activity, because they were too flexible and were not detected in the electron density maps (Fig. S10). We therefore attempted to characterize the structure of CINV1 by small-angle X-ray scattering (SAXS) to gain insights into the mechanistic basis of CINV1 regulation by its flanking termini.

### Structural modeling suggests flanking regions form entropic bristle suppressing CINV1 activity

Synchrotron SAXS was measured for the full-size rCINV1 (residues 1-551 bearing GPH extra residues at the N-terminus) and *in vitro* truncated rCINV1tr (Fig. 5A), each collected at four protein concentrations spanning 0.6-7 mg/ml. These concentration data were used to construct one SAXS curve for each sample extrapolated to zero protein concentration, which was used for the determination of structural parameters in solution (Table 2) and modeling. SAXS-based MW determination for rCINV1 and rCINV1tr confirmed hexameric assembly for both proteins within just 5% error, whereas *R*_g_ values of 51.1 and 45.5 Å, respectively (Table 2), indicated marked size and shape differences. Consistent with this, *P*(*R*) distributions revealed for rCINV1tr the bell shape with *R*_max_ of ∼140 Å; while for rCINV1 *R*_max_ was substantially larger (246 Å). The shape of the distribution differed from rCINV1tr mostly by the extended right tail in the former (Fig. 5B), suggestive of flexible regions extending far beyond the rigid protein core. While the Porod volume (*V*_P_) for rCINV1tr (∼497,000 Å^3^) was consistent with the globular particle having the ∼310 kDa mass (*V*_P_/1.6), *V*_P_ of the full-size rCINV1 (∼783,000 Å^3^) was much larger than expected for a globular particle with the ∼385 kDa mass (*V*_P_/2), again indicating increased flexibility that decreases average protein density on the periphery.

**Table 2.**
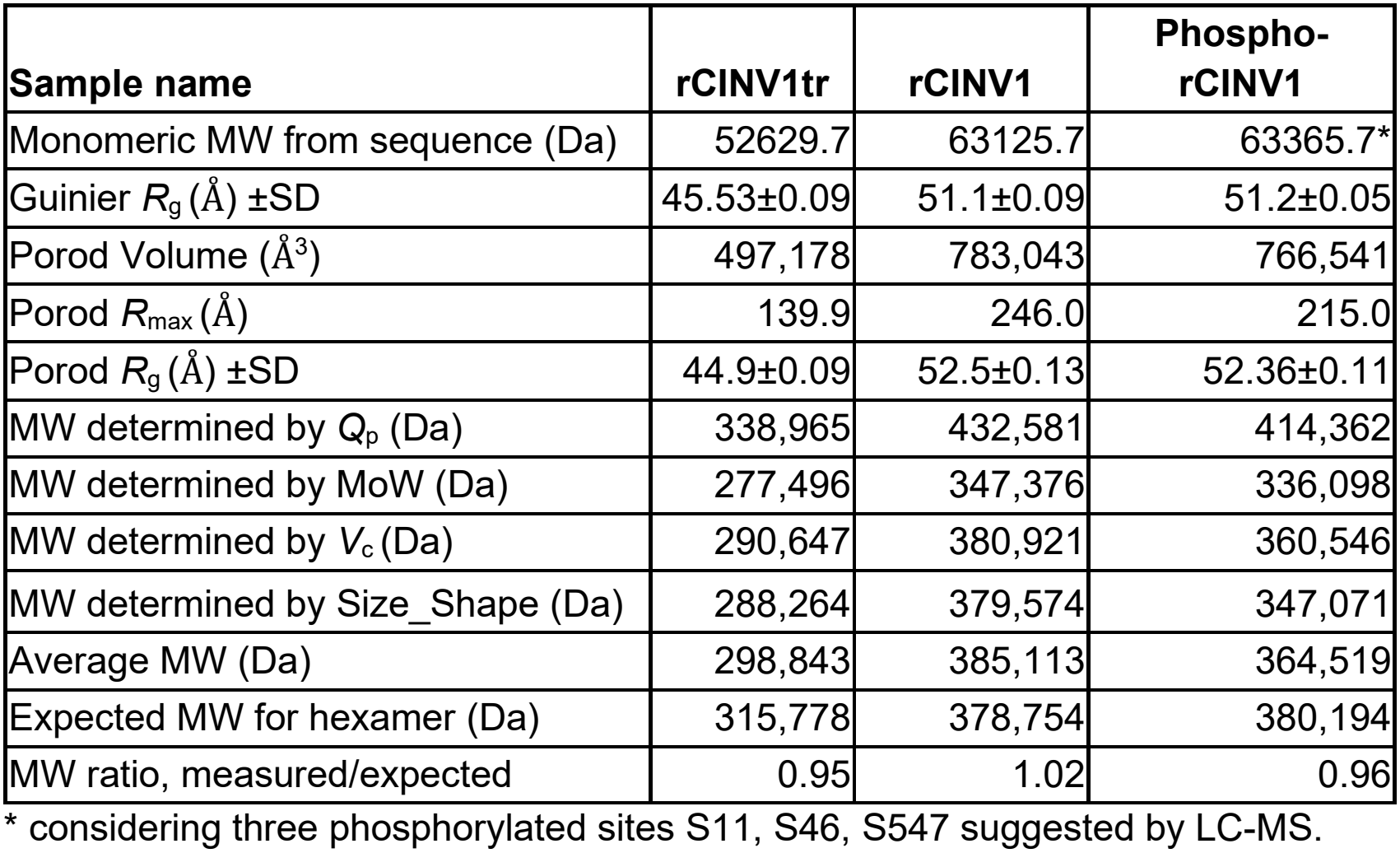
Structural parameters of CINV1 samples in solution determined by SAXS.

**Fig. 5.**
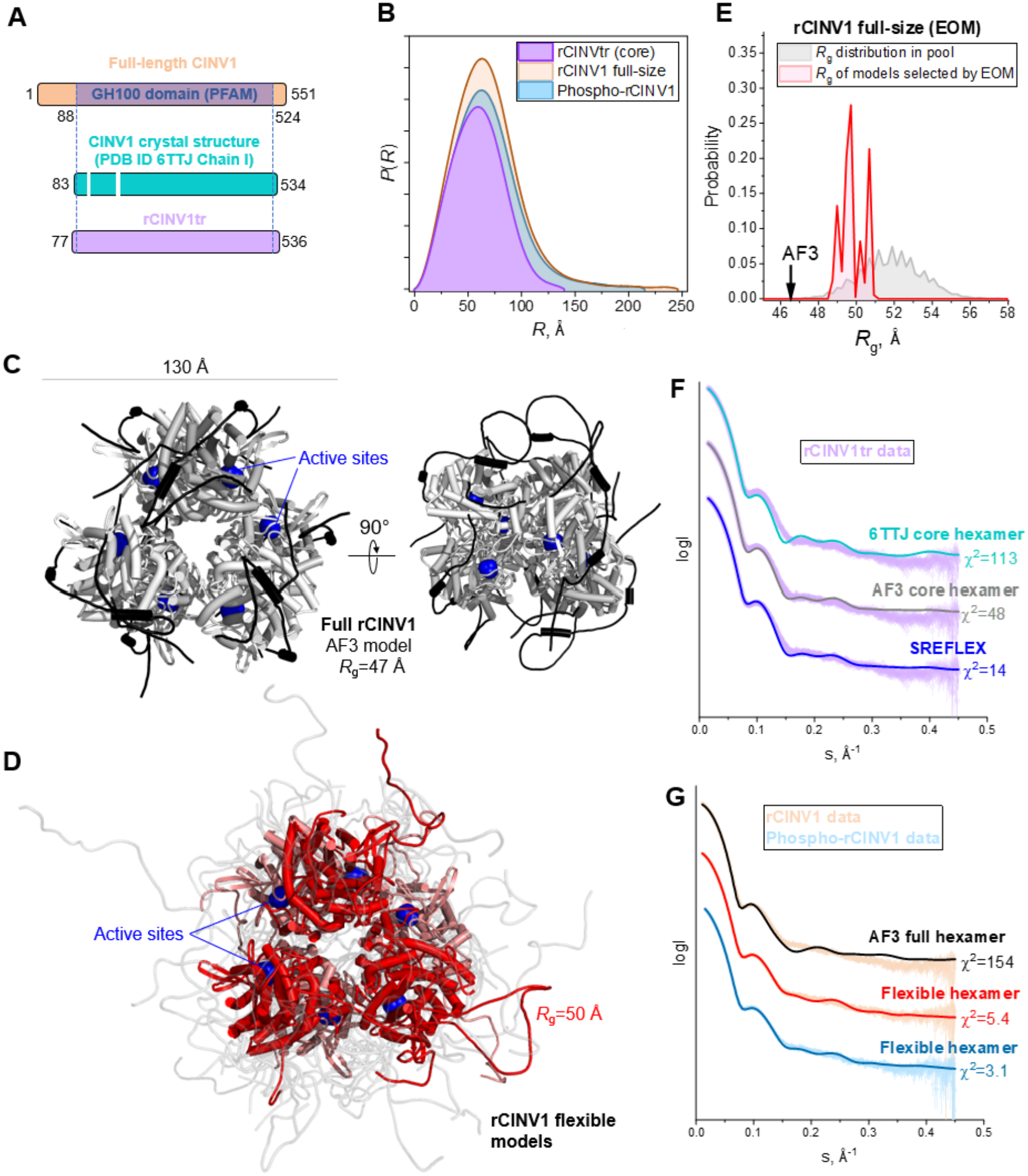
*A. thaliana* CINV1 forms hexameric assembly with rigid core and flexible flanking regions. **A**. Domain structure of *A. thaliana* CINV1 showing the location of catalytic GH100 domain and flanking N- and C-terminal tails aligned with the core fragment resolved in the crystal structure 6TTJ [10] and rCINV1tr construct representing the isolated core. Incompletely modeled loops in the 6TTJ structure are shown by white gaps. **B**. Pairwise distance distribution function determined from the SAXS profiles of full-size rCINV1, rCINV1tr, and phosphorylated rCINV1. **C**. AlphaFold 3 model of the full-size rCINV1 hexamer showing the location of the flanking regions and active sites (occupied by glycerol molecules, blue spheres); two orthogonal views are presented. *R*_g_ and characteristic size of the model are shown. **D**. Full-size flexible models of rCINV1 hexamer generated by RANCH [43] and validated against the SAXS data for the full-size rCINV1 (ten models with the best fits are presented superimposed over the hexameric core). The best-fitting model is shown by red cartoon along with the *R*_g_ value. **E**. *R*_g_ distribution in the whole RANCH-generated pool of 10,000 models compared to models selected by Ensemble Optimization Method (EOM) [43]. Average *R*_g_ (46.57±0.36 Å) across fifty AlphaFold 3-generated models of the full-size rCINV1 is shown by arrow for reference. **F**. Approximation of the SAXS data for rCINVtr by crystallographic hexamer (6TTJ, [10]), AlphaFold 3-derived hexamer of the core and the latter elastically distorted by SREFLEX [40] to reflect motions along the normal modes. **G**. Approximation of the SAXS data for the full-size rCINV1 by the best-fitting AlphaFold 3-derived model of the full-size rCINV1 or the best-fitting flexible model presented on panel D. For comparison we approximated the SAXS data for the full-size rCINV1 phosphorylated by CPK3 *in vitro* (*vide infra*) by its best-fitting flexible model selected from the same RANCH-generated flexible pool.

Interestingly, AlphaFold 3 modeling of the full-size rCINV1 produced very similar models with an average *R*_g_ of 47 Å and rather compact N- and C-terminal tails wrapped around the hexameric protein core concealing six active sites (Fig. 5C). These models barely exceeded 130-140 Å, a characteristic dimension of the hexameric core (Fig. 5C), and were apparently smaller than suggested by the experimentally determined *R*_g_ (51.1 Å) and *R*_max_ (246 Å).

The SAXS profile for rCINV1tr could be reasonably approximated by crystallographic hexamers of AtCINV1 (PDB: 6TTJ [10]) and AvInvA (PDB: 5GOR [9]), although incomplete loops resolved in the crystal structure of AtCINV1 worsened the fit (Fig. S10). AlphaFold 3 modeling of rCINV1tr removed this discrepancy, and the remaining misfits could be further decreased by considering normal mode movements within the core hexamer calculated by SREFLEX [40] (Fig. S10). Overall, the core size and shape inferred from the atomistic model of the CINV1 core was consistent with the *ab initio* molecular envelope calculated by DAMMIF [41] (Fig. S10). The flanking regions of rCINV1, totalling ∼16% by mass (Table 2), were modelled based on the hexameric core and the SAXS profile for the full-size rCINV1, using CORAL [42] or EOM [43]. In the first case, the terminal segments were flexibly moved around the core during a simulated annealing procedure that minimized the discrepancy between the experimental SAXS profile and the one calculated from each distinct model by CRYSOL [44]. Very good fits (χ^2^ ∼5) could be obtained by realistic individual models calculated in parallel runs, although exact conformations of the flanking regions differed (Fig. S11). In the second case, we sampled all possible conformations of the tails by RANCH [43] and then sorted 10,000 models thus obtained by the quality of their fits to the experimental SAXS profile for the full-size rCINV1. Fig. 5D demonstrates ten best-fitting models showing different conformations of the termini, with the one providing the best approximation of the experimental data (χ^2^ ∼5) marked red. Notably, by ensemble modeling we found that models more compact than average among the 10,000 models in the pool were selected by the genetic algorithm, whereas extended models from the rightmost part of the pool were not (Fig. 5E). Nevertheless, the selected models had *R*_g_ values (48.5-51.1 Å) much larger than the average *R*_g_ of the AlphaFold 3-generated models of the full-size rCINV1 (46.6 Å). This analysis indicates that rCINV1 is likely represented by molecules with the compact folded hexameric core surrounded by flanking regions with rather compact conformations yet dynamically sampling the restricted conformational space around the core. An exemplary flexible model of the full-size rCINV1 generated by EOM provided fit with χ^2^ of 5.4, whereas the fits of the full-size rCINV1 models generated by AlphaFold 3 were unsatisfactory (χ^2^ >100). This contrasted with the reasonable description of the hexameric CINV1 core by AlphaFold 3 (Fig. 5F,G), indicating the complexity of the CINV1 structure associated with its intrinsically disordered flanking regions.

While the CINV1 core is highly conserved in cytosolic invertases, the flanking regions are radically more variable (Fig. 4A, Fig. S11). Nevertheless, we noticed an island with increased conservation between residue 29 and 50 in cytosolic invertases, and considered that this segment can interact with the core *in-cis* thereby directly affecting CINV1 activity (Fig. S11). In this case, we first attempted co-folding of six segment 29-50 copies with the hexameric core and generated 10 models by AlphaFold 3. Although pLDDT values for the segment residues were <52, indicating limited confidence in the exact predicted conformation, all models placed the segment consistently against the CINV1 subunits (Fig. S11). Based on this structural blueprint, we analyzed tentative anchoring of the segment 29-50 in the core and modeled the complete structure of CINV1 with the remaining flexible parts by CORAL [42], seeking for a conformation best fitting the SAXS profile for the full-size rCINV1. However, the fit quality was always inadequate (χ^2^ ∼300). The same SAXS profile could be described incomparably better (χ^2^ = 5.6) by the flexible rCINV1 hexamer with no segment 29-50 anchoring (Fig. S11), indicating that at least under our experimental conditions no specific interactions *in-cis* occur between the core and the N-terminal segment 29-50 that is most conserved in cytosolic invertases.

In the recent study, another part of the N-terminus, the so-called motif-16 (residues 60-74) was proposed to play an autoinhibitory role by direct binding to the invertase core, which was confirmed by testing the interaction between the corresponding peptide and the isolated core, yet no structural or mechanistic explanation was provided [11]. We asked if such interaction can take place *in-cis*, i.e. in context of the single hexameric molecule of full-size CINV1. To this end, we first modeled possible interaction of the hexameric core with six copies of motif-16 by AlphaFold 3 [26]. This indeed produced complexes with consistent placement of the motif-16 peptides within the active sites of CINV1 (Fig. S12). Although this would readily explain the observed autoinhibitory action of the N-terminal tail, our scrupulous structural analysis strongly suggested that an equivalent interaction is sterically impossible within the same molecule of CINV1 hexamer, because the motif-16 sequence is located too close to the start of the core sequence: for this to occur, the ^75^ARNSFEPH^82^ linker octapeptide would have to cover a distance of as large as 34 Å, which is not possible neither within a single CINV1 polypeptide chain nor within a dimer within the hexamer (Fig. S12), unless serious, yet undefined rearrangements take place in the core.

Together, our SAXS-based modeling suggests that the disordered flanking regions of CINV1 dynamically sample many conformations within the rather compact space around the hexameric core. This forms an entropic bristle or barrier that restricts access to the active sites located within the CINV1 core, even without requiring specific motif binding at the core. Finally, the barrier could be fully dismantled by proteolytical processing of the termini, unleashing the high activity of the core. Based on the concept of entropic bristle formed by the disordered flanking regions, we hypothesized that posttranslational modifications and partner protein binding specifically at the flanking regions might be effective at modulating CINV1 activity.

### Stepwise enhancement of CINV1 activity upon phosphorylation and 14-3-3 protein binding

In CINV1 all known *in vivo* phosphorylation sites are located only at the N- and C-termini (Fig. S13). This suggests that the termini are important regulatory regions. It is known that CPK3 kinase phosphorylates CINV1 at S547 in the C-terminus [12] (Fig. 6A). Besides S547, the surroundings of the three more *in vivo* phosphosites match the CPK3 kinase recognition motif (Fig. S13) [45]. By *in vitro* phosphorylation we confirmed that rCINV1 is effectively phosphorylated by CPK3 (Fig. 6B). We identified fourteen phosphosites using LC-MS/MS, twelve are located at the N-terminus, one, namely S547, is at the C-terminus, and one site is in the core (S174) (Fig. 6A). The thirteen phosphosites in the termini match exactly with *in vivo* sites (the sole core site S174 was not identified *in vivo*). Using denaturing PAGE with urea we found that progressively phosphorylated preparations of phospho-rCINV1 migrated as three distinct bands on the gel, suggesting that at least three main *in vitro* CPK3 phosphorylation sites are present in CINV1 (Fig. S13). We hypothesize that the three phosphorylated residues are S11, S46, and S547, which were confirmed by at least two unique phosphopeptides (Fig. S13).

**Fig. 6.**
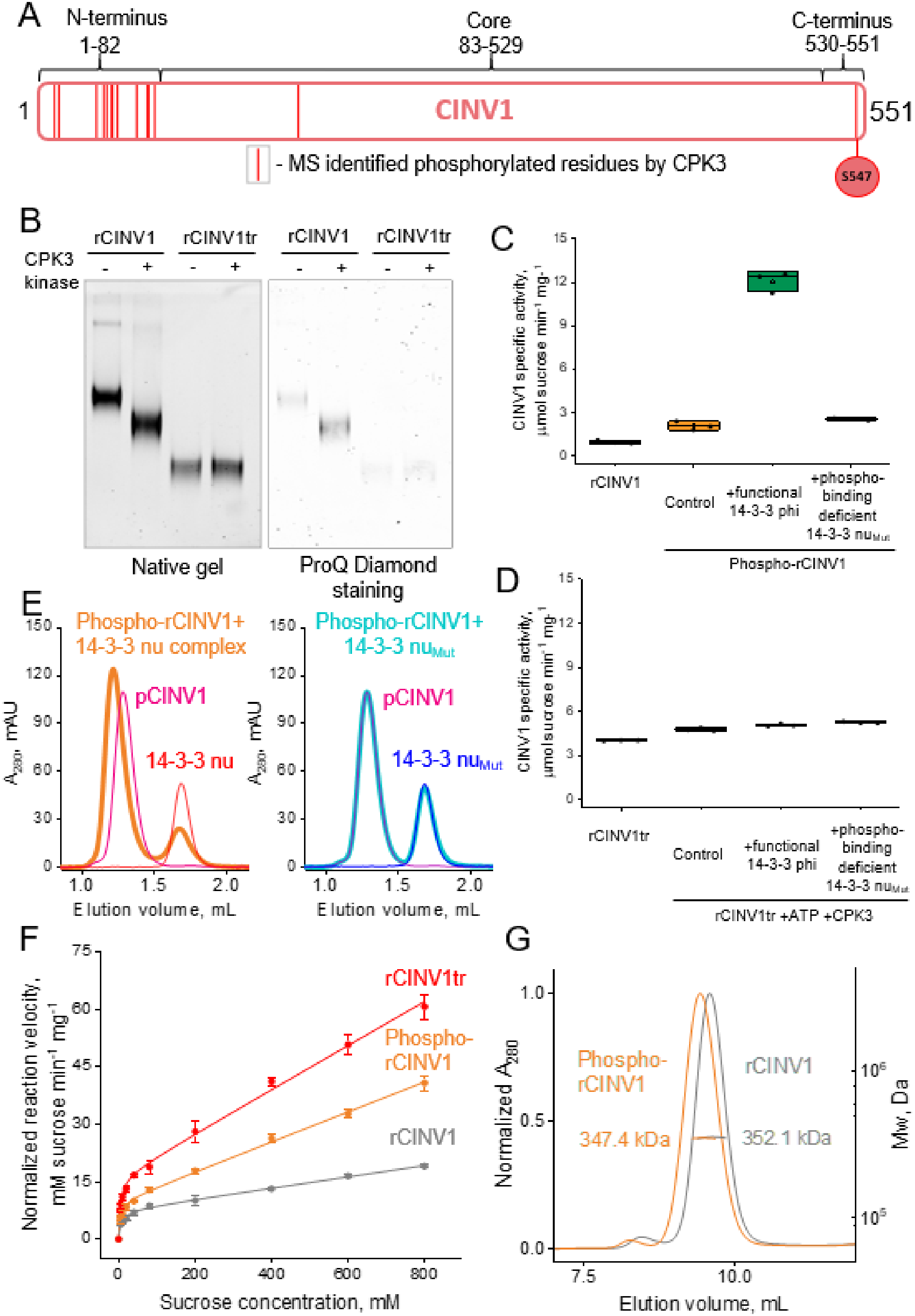
CINV1 activation by CPK3 phosphorylation and consequent 14-3-3 protein binding. **A.** Location of rCINV1 sites phosphorylated by CPK3as identified by mass-spectrometry (MS). 14-3-3 binding phosphosite S547 is highlighted [12]. **B.** Analysis of CINV1 phosphorylation by electrophoretic mobility shift analysis in native PAGE and ProQ staining of the same gel. **C.** Invertase activity after CINV1 phosphorylation and interaction with functional 14-3-3 phi protein and phospho-binding deficient 14-3-3 nu_Mut_. 14-3-3 proteins were taken at concentrations 30 μM. Box plot shows mean ± SD (*n*=3), the median is represented by the central line. **D.** Analogous activity analysis as on **C**, conducted with rCINV1tr, incubated with CPK3 and ATP, and assayed with 14-3-3 (the scale is preserved). Box plot shows mean ± SD (*n*=3), the median is represented by the central line. **E.** Analysis of phospho-CINV1 interaction with functional 14-3-3 nu or binding-deficient 14-3-3 nu_Mut_ performed by SEC. **F.** Comparison of substrate-velocity curves for phospho-rCINV1, rCINV1, and rCINV1tr. The curves were fitted using the biphasic equation. Errors represent ± SD (*n*=3). **G.** SEC-MALS analysis of rCINV1 and phospho-rCINV1 preparations, illustrating the slightly shifted elution time, but preserved molecular mass and the oligomeric state.

We found that upon phosphorylation CINV1 activity elevates ∼2 times (Fig. 6C). In contrast, rCINV1tr is not phosphorylatable under identical conditions (Fig. 6B) and its activity remains unchanged after CPK3 treatment (Fig. 6D). Hence, the regulatory phosphorylation sites that modulate CINV1 activity are located in the termini.

It is known that phosphorylated CINV1 interacts with 14-3-3 proteins and that this interaction results in the enzyme activation [11,12]. Notably, in our work phospho-rCINV1 activity increased nearly 6-fold in the presence of *A. thaliana* 14-3-3 phi (Fig. 6C). We obtained qualitatively similar results for 14-3-3 nu. In the presence of the phosphopeptide-binding deficient 14-3-3 protein, 14-3-3 nu_Mut_, the enzyme activity remained unchanged, therefore the observed activity increase is specific for 14-3-3’s ability to bind phosphorylated motifs within partner proteins (Fig. 6C). In contrast, after incubation with CPK3, rCINV1tr activity remained unchanged even after treatment with either 14-3-3 phi, 14-3-3 nu, or 14-3-3 nu_Mut_ (Fig. 6D). Therefore, the unstructured N- and C-termini are responsible for the 14-3-3-dependent regulation of CINV1 activity. Using SEC we showed that 14-3-3 nu directly interacts with phospho-rCINV1, increasing the elution time and intensity of the formed protein complex (Fig. 6E). The interaction occurs in a phosphorylation-dependent manner, because the phosphopeptide-binding-deficient 14-3-3 nu_Mut_ left the phospho-rCINV1 peak unchanged, indicating no protein-protein binding (Fig. 6E). Phosphorylation elevated the v([S]) curve (Fig. 6F) by increasing the slope parameter (*CL*_int_) whereas *K*_m_ decreased and *V*_max_ increased (Table 1). The v([S]) curve of phospho-rCINV1 had an intermediate position between the full-length rCINV1 and the truncated rCINV1tr curves (Fig. 6F). Based on SEC-MALS, Phospho-rCINV1 displayed an increased apparent hydrodynamic size at the same absolute molecular mass and oligomeric state (Fig. 6G). This indicated that phosphorylation can alter rCINV1 conformation or interparticle interaction. Since the protein core remains unphosphorylated, we hypothesized that the N- and C-termini could be responsible for the different behavior of the phospho-rCINV1 sample. To gain structural insight, we measured synchrotron SAXS data also for this sample. Consistent with the presence of the phosphorylated flanking regions, structural parameters of phospho-rCINV1 in solution were strikingly different from those of truncated rCINV1tr (Table 2) and flexible rCINV1 hexamers from the pool generated for the full-size rCINV1 provided excellent fits to the SAXS curve obtained for phospho-rCINV1 (Fig. 5G). Surprisingly, we found that phospho-rCINV1 exhibited a smaller *R*_max_ and *V*_p_ at almost indistinguishable *R*_g_ values compared with the corresponding parameters of unphosphorylated full-size rCINV1 (Table 2). This indicated a slight compaction of the ensemble of phospho-rCINV1 conformations, which might took place due to intramolecular charge clamps between the phospho-groups and 11 arginine residues present in the flanking regions or due to the docking of the phosphorylated flanking regions onto positively charged patches scattered on the rCINV1 core surface (Fig. S14). Either effect can freeze motions and reduce the conformational space around the core sampled by the flanking regions as a result of phosphorylation, thereby altering access to the active sites and efficiency of catalysis and placing substrate-velocity curve of phospho-rCINV1 in the intermediate position between those of rCINV1 and rCINV1tr (Fig. 6F).

Thus, phosphorylation at the termini can allosterically affect CINV1 activity by modulating the conformational dynamics of the autoinhibitory termini.

## Discussion

Despite the existence of a number of publications on CINV1 from *A. thaliana*, little is known about the biochemical and structural properties of this enzyme and regulation of its activity. For instance, the oligomeric state of CINV1 in solution, which is a crucial characteristic of enzymes, has not been reported. The known oligomeric structures of homologs, A/N invertases A and B from cyanobacterium *Anabaena sp.*, are known to be hexamer and dimer, respectively [8,9]. Plant invertases were previously reported to be tetramers (soybean alkaline invertase from hypocotyls [46], alkaline invertase from rice etiolated shoots [47], faba bean cotyledon alkaline invertase [48]) or octamers (neutral invertase from carrot [49]). However, the oligomeric properties in these studies were examined by SEC and it is known that SEC separates molecules according to hydrodynamic size and therefore it gives only an estimation of real molecular masses. Using a gold standard combination of techniques, SEC-MALS and SAXS, we have shown here that, regardless of its origin, whether native or recombinant, CINV1 forms stable hexamer in solution.

Without reducing agents in purification buffers rCINV1 tends to form multimers and increase specific activity possibly due to the formation of disulfide bonds. Because the cytosol is a reducing environment, we propose that these modifications do not normally occur with CINV1 in plant cells. However, A/N invertases were linked with oxidative stress and reactive oxygen species (ROS) signaling pathways [50–53]. Therefore, oxidation, formation of the disulfides, and subsequent conformational and enzyme activity changes may occur *in vivo* upon activation of ROS signaling pathways.

With respect to enzymatic properties, we demonstrated here that CINV1 follows a biphasic kinetic model. As this non-Michaelis-Menten behavior is somewhat atypical, we first considered whether the chosen enzymatic assay might introduce artifacts and therefore performed a series of orthogonal tests. Under the conditions used, the curve obtained with the standard yeast invertase showed no signs of biphasic behavior and agreed well with previously reported data [31]. Likewise, measurement of glucose concentration via a coupled enzyme reaction, a method widely used previously [12], yielded an identical biphasic curve for CINV1. In our work, various CINV1 preparations, irrespective of their origin, consistently exhibited biphasic kinetics across independent experiments and we did not observe standard hyperbolic Michaelis-Menten curves in the case of CINV1. We therefore conclude that biphasic kinetics is an intrinsic attribute of CINV1. Three previous studies analyzing the v([S]) dependencies of the CINV1 enzyme have used the standard Michaelis-Menten model to determine enzymatic parameters [22,51,54]. They reported *K*_m_ values differing by an order-of-magnitude - 8.4, 18.4 and 99.4 mM. Importantly, Tracy et al. demonstrated that fitting biphasic kinetic data with the Michaelis-Menten equation inevitably leads to overestimation of the *K*_m_ and *V*_max_ values [30]. To select a proper fitting model it is particularly important to measure reaction velocities on a large scale of substrate concentrations. Yet, previous studies analyzing CINV1 enzymatic parameters did not use sucrose concentrations larger than 300 mM. In the case of CINV1, the biphasic model shows little apparent difference from the Michaelis-Menten model under substrate concentrations below 200 mM, and these two models can easily be confused, as shown using our experimental data in Fig. S15, however, approximation of the data by each of these models gives a distinct set of parameters, including the substantially different *K*_m_ values (6.9 vs 13.9 mM). Native A/N invertases have been shown to exhibit non-Michaelis-Menten kinetic properties in some historical works [55] [56] but this has not been broadly discussed as an intrinsic property of invertases and was largely overlooked in the following studies.

Notably, the mechanistic reasons behind the non-typical enzymatic behavior of invertases have not been duly discussed in the modern literature. Preservation of biphasic kinetics after removal of the flanking termini in rCINV1tr indicates that the catalytic behavior originates from subunit interplay within the core and from interconnected and complex functionality of individual monomers within hexameric CINV1.

The two catalytic phases underlying the biphasic behavior could potentially have been explained by progressive oligomer dissociation during catalysis, yielding monomers with higher activity and altered enzymatic properties. However, this is not the case for CINV1, as we demonstrated that the CINV1 hexamer resists dissociation in physiological concentrations, including in the presence of sucrose (Fig. S3).

Biphasic kinetics can generally be explained by negative cooperativity, which results in negative interactions between monomers within an oligomer, leading to heterogeneity in catalytic sites [57]. For example, hexameric bovine glutamate dehydrogenase with negative cooperation revealed a non-linear Linuiver-Burk plot, accounting for non-Michaelis-Menten kinetics [58,59]. Dimeric alkaline phosphatase from *E. coli* exhibited negative cooperation with atypical kinetics [60,61]. In these cases, tight contacts between oligomer subunits facilitated the transmission of conformational changes between active sites, resulting in catalytic heterogeneity. At present it is not clear whether similar crosstalk is relevant for CINV1 and whether it can explain the observed biphasic kinetics.

Alternatively, biphasic models of catalysis by enzymes can also be explained by the existence of two different conformations of substrate that bind to an enzyme with different affinities [30]. Fortunately, sucrose was captured in two conformations in the active sites in InvA hexamer crystal structure (PDB: 5GOP) [9]. Sucrose molecules in chain A (ASuc_A_) and chain C (ASuc_C_) have close glycosidic torsion angles φ (85.5° and 92.8°, respectively), but substantially different ψ angles (−150.7° and −36.1°) (Fig. S15). This forces glucose moieties to adopt nearly the same conformation, but the relative position of fructose gets distinctly different (Fig. S15, Fig. S16). In ASuc_A_ the fructose moiety is bound by six hydrogen bonds, whereas in ASuc_c_ there are only three (Fig. S16). Hence InvA is probably more affine towards ASuc_A_ conformation than ASuc_C_ conformation. Catalytic residues (D188 and E415 [9]) both in chain A and C adopt nearly the same conformation. Therefore, if catalysis is compatible with both sucrose conformations, the observed situation could explain the biphasic behavior of A/N invertases. Moreover, the distances from catalytic E415 to the presumed nucleophilic water molecule Wat1 [9] and from Wat1 to C1 atom of glucose residue are increased in the case of InvA with bound ASuc_C_ conformation compared to InvA bound to ASuc_A_ conformation. Hence the catalysis presumably occurs more readily with ASuc_A_ rather than with ASuc_C_, producing the effect of the two possible phases of catalysis. Interestingly, in InvB crystal structure (PDB: 5Z74 [8]) sucrose conformation in the active site (BSuc_A_) is very similar to ASuc_C_ (Fig. S15, Fig. S16). In the context of plant physiology, biphasic behavior and the absence of substrate inhibition allows the CINV1 to operate efficiently across a broad range of substrate concentrations.

In this paper, we described the inhibitory effect of CINV1 termini on the invertase activity. Regulation of invertases by its C-terminus is well-described; it involves interactions with regulatory 14-3-3 proteins and results in activation of the enzyme [12], although the mechanistic details are missing. While our paper was being written, work by Fan et al. on the role of the hexapeptide on autoinhibition of plant cytosolic invertases was published [11]. According to these authors, the N-terminus of invertases plays a larger inhibitory role than the C-terminus. Particularly, the authors showed that in the N-terminus a short motif (motif-16 [11]) is responsible for the inhibitory effect of the N-termini (sequence ^61^SPRGRSVLDTPLSS^74^ in *A. thaliana* CINV1). Yeast two-hybrid and *in vitro* activity assays performed in the presence of the motif-16 peptide suggested that regulation involves intramolecular interactions between motif-16 and the CINV1 active site, however no structural evidence was provided [11]. Using AlphaFold 3, we repeatedly predicted the structure of the motif-16 peptide in complex with a core CINV1 hexamer (residues 77-536, as in rCINV1tr) and obtained models in which the peptide was bound to the active site (Fig. S12). Replicate modelling runs yielded similar structural models. However, attempts to position the peptide in a state embedded within the N-terminus, as it would occur in the full-length enzyme, led to a contradiction: the motif cannot reach the point at which it begins. We therefore conclude that motif-16 experiences sterical limitations and cannot reach the active center without substantial structural rearrangements in the core.

Furthermore, we detected that the segment corresponding to the motif-16 (residues 61-74) has a very low conservation score and thus is unlikely to be universally important for the autoinhibition in cytosolic invertases. Instead, we detected a much more conserved segment spanning residues 29-50 in the N-terminus of CINV1 and hypothesized that it can directly bind to the core. Although AlphaFold 3 supported the possibility of such interaction, SAXS-based modeling of the full-size rCINV1 with the segment 29-50 anchored at the core resulted in models with inadequate fits to the experimental SAXS profile because of being too rigid and compact. At the same time, CINV1 hexamer with flexible flanking regions could well describe the experimental SAXS data. Therefore, instead of a previously proposed autoinhibitory model with termini binding directly within the core, we propose a model of autoregulation of CINV1 activity by entropic bristle formed by fluctuating disordered N- and C-termini which dynamically sample a conformational halo around the core and thereby block the access to the active site for substrate. Similarly, T-Cell Protein Tyrosine Phosphatase (TCPTP) was shown to have an extended disordered C-terminus, which exhibits fluctuations near the active site like a ‘windshield wiper’, limiting the accessibility of the active site for substrates, which was suggested based on the SAXS and NMR data [62].

A potentially relevant regulatory mechanism for CINV1 activity may be represented by its partial proteolysis. In this work, we revealed that nCINV1 isolated from *A. thaliana* roots in the presence of inhibitors of all main protease classes lack the flanking regions and has specific activity much greater than recombinant rCINV1. Notably, nCINV1 preparation is similar to its model, *in vitro* proteolyzed rCINV1tr, in the hexamer (Figs 1F and 4C) and monomer (Figs 1G and 4B) molecular masses, peptide coverage by MS (Figs S1 and S9), and a relatively high level of specific activity (Figs 1H and 4E). We hypothesize that similar to rCINV1tr, nCINV1 may also be insensitive to regulation neither by phosphorylation, nor by 14-3-3 proteins. Therefore, we speculate that targeted proteolysis may serve an additional layer of regulation for A/N invertases *in vivo*. In the recent study by Fan et al., CINV1 homolog from *Hevea brasiliensis*, HbNIN2, isolated from latex, also migrated on SDS-PAGE as at least two protein bands [11], indicative of similar proteolytic processing of the invertase. Therefore, the regulation of CINVs by partial proteolysis may tentatively be spread wider across land plants rather than be exclusively specific to *A. thaliana*.

We found that phosphorylation by CPK3 at the termini leads to activation of CINV1. Subtle changes in structural parameters for phospho-rCINV1 compared with its unphosphorylated counterpart suggests compaction of its molecules due to internal charge clamps and/or transient interaction of the negatively charged phospho-groups with the positively charged patches on the hexameric core (Fig. S14). This inevitably modifies but does not abolish the effect of the entropic bristle, explaining the intermediate position of the kinetic curve of phospho-rCINV1 between rCINV1 and rCINV1tr.

Interestingly, phosphorylation alone increased CINV1 activity by ∼2 times, while phosphorylation and consequent interaction with 14-3-3 protein increased the activity by ∼12 times. However, complete removal of the termini by proteolysis increased activity by only 3 times. Therefore, 14-3-3-dependent activation is not explained solely by rearrangements of the termini conformation, it involves an additional, yet unknown factor leading to activation. Perhaps, this factor is a conformational change in the CINV1 core resulting from formation of secondary contacts with 14-3-3 outside of the primary phosphopeptide-binding residues. Structural studies with mammalian enzymes and their complexes with 14-3-3 regulators show that contacts beyond the phosphorylated motifs, together with 14-3-3-induced conformational changes, can modulate partner function in a target-specific manner, resulting in activation, as in the case of 14-3-3 zeta with AANAT complex [63] or inhibition, as in the case of 14-3-3 gamma with CaMKK1 [64]. The plant florigen complex exemplifies the involvement of the primary, phosphorylation-dependent interactions between 14-3-3 and FD transcription factor and the secondary interface with Hd3a [65]. Likewise, we hypothesize that the 14-3-3-recognized phosphosite at S547 serves as an anchor and the following involvement of secondary 14-3-3-CINV1 interfaces leads to activity enhancement. According to this hypothesis, there may be another yet unknown regulatory region in CINV1 responsible for the substantial activation of the enzyme. Future structure-based research is needed to uncover the mechanism of 14-3-3-dependent CINV1 activation.

## Materials and Methods

### Plant growth conditions

*Arabidopsis thaliana* seeds (ecotype Columbia-0, Col-0) were obtained from the All-Russia Research Institute of Agricultural Biotechnology. We grew *A. thaliana* plants in a custom hydroponic system, previously described in detail [66]. Briefly, seeds were stratified on wet filter paper on a Petri dish at 4 °C for 3 days. Following germination, seedlings were transferred onto the perforated lids of 1.5 mL microcentrifuge tubes filled with 0.7% agarose prepared in ¼ Hoagland’s solution. At the age of 3 weeks, the plants were transferred to an aerated hydroponic system consisting of a 5 L container with 50 mL falcon tubes with perforated lids. The hydroponic solution was continuously aerated using a standard aquarium air pump. The cultivation conditions were maintained at 20-22 °C with a 16 h/8 h day/night regime and a photon flux density of nearly 170 μmol * m^-2^ *sec^-1^. Roots were harvested from 4-5-week-old plants and immediately frozen in liquid nitrogen.

### Isolation of CINV1 from native source

For analytical CINV1 isolation frozen roots (2.4 g wet weight) were ground to a fine powder in a mortar and pestle precooled in liquid nitrogen. All subsequent manipulation steps were performed on ice using ice-cold buffers. The ground roots were resuspended in an extraction buffer containing 50 mM Tris-HCl (pH 8.0), 300 mM NaCl, 10 mM β-mercaptoethanol (β-ME), 0.1% polyvinylpolypyrrolidone (PVPP), 0.1 mM phenylmethylsulfonyl fluoride (PMSF), 1 mM EDTA, and a protease inhibitor cocktail (ThermoFisher Scientific A32955). DNA disruption was performed via brief sonication for 2 min. The lysate was centrifuged at 50,000 × g for 30 min at 4 °C, and the resulting supernatant was subjected to fractionation with ammonium sulfate (AS) in three steps: 20%, 40%, and 60% AS saturation. Proteins precipitated at 40% AS saturation were solubilized in resuspension buffer (50 mM Tris-HCl (pH 8.0), 300 mM NaCl, 10 mM β-ME, 0.1 mM PMSF, and 1 mM EDTA) and dialyzed in buffer containing 20 mM Tris-HCl (pH 8.0), 150 mM NaCl, 5 mM β-ME, and 0.1 mM EDTA. To remove any possible native CINV1 phosphorylation, the dialyzed samples were supplemented with MnCl_2_ to a final concentration of 1 mM and subjected to λ-phosphatase reaction for 30 min at room temperature [67]. The resulting preparation was subjected to anion-exchange chromatography (AEC) on HiTrap Q HP column (Cytiva) and eluted via a linear gradient from 150 to 500 mM NaCl in 20 mM Tris pH 8.0. All fractions displaying A/N invertase activity at pH 8.0 were pooled, concentrated and subjected to semi-preparative size-exclusion chromatography (SEC) on Superdex 200 Increase 10/300 column (Cytiva) equilibrated with SEC buffer (20 mM Tris, 300 mM NaCl, 3 mM NaN_3_, 5 mM β-ME). A/N invertase-active fractions were pooled and concentrated.

Determination of enzymatic characteristics of the CINV1 from the native source required additional material and we performed purification on a larger scale. The procedure was identical except the following: (1) We started from ∼30 g of roots; (2) Tris-HCl was replaced with HEPES-NaOH (pH 8.0) in all purification buffers; (3) fractional protein precipitation steps were 30%, 50%, and 70% AS saturation, the maximal A/N invertase activity was detected in the sample precipitated at 50% AS saturation; (4) λ-phosphatase reaction [67] was performed after SEC and the dephosphorylated preparation was on-column exchanged into SEC buffer.

### Molecular cloning

Synthetic sequences of CINV1 (Uniprot ID Q9LQF2) and the CBM66, optimized for expression in *Escherichia coli*, were purchased from Tsingke Biotech. CINV1 sequence was cloned into pET28, pET28-MBP, and pET28-CBM66 plasmids (kanamycin resistance) as well as into the pET15 plasmid (ampicillin resistance) utilizing the *NdeI* and *XhoI* restriction sites. Full-length CPK3 (Uniprot ID Q42479) sequence was obtained by re-amplification from *A. thaliana* cDNA by CPK3 F and CPK3 R primers (Table S1). The cDNA was synthesized from total RNA extracted from *A. thaliana* cell culture using Magnus Revertase (Evrogen). CPK3 was cloned into the pET28 vector in two sequential steps: first, via the *NdeI*–*XhoI* sites, and second, via the *NdeI*–*NdeI* sites, followed by verification of the insert orientation and Sanger sequencing. 14-3-3 phosphobinding-deficient mutant nu_Mut_ R133A Y134F was obtained by point mutagenesis of 14-3-3 nu sequence (Uniprot ID Q96300) using nuMutF and nuMutR primers (Table S1). Correctness of sequences was verified by DNA Sanger sequencing.

### Recombinant protein expression

*E. coli* BL21(DE3) cells were chemically transformed with the respective molecular constructs. To determine the optimal fusion partner for CINV1, we conducted a series of test expressions in which the cells harboring four different fusion constructs were cultivated as a single batch in 60 mL of Luria-Bertani (LB) medium at 37 °C and 180 rpm. Once the OD_600_ reached 0.6, the cultures were cooled to 10–15 °C, and protein expression was induced by isopropyl β-D-1-thiogalactopyranoside (IPTG) at final concentration of 0.2 mM. Expression continued for 20-23 h at 18 °C and 180 rpm. For preparative expression of CBM66-CINV1, the cells were grown in 1 L of LB medium in 5 L flasks following the protocol described above. Expression of 14-3-3 nu_Mut_ and CPK3 continued for 18 h at 18 °C after induction with 0.2 mM IPTG.

### Recombinant protein purification

The cells were harvested by centrifugation and resuspended in an IMAC buffer (50 mM HEPES, 300 mM NaCl, 10 mM imidazole, pH 8.0). Prior to sonication, PMSF and β-ME were added to final concentrations of 0.2 mM and 15 mM, respectively.

For test IMAC purification, the lysate was clarified by centrifugation (21,000 × g, 20 min, 4 °C), and the supernatant was loaded onto a HisCap 6FF column (Smart-Lifesciences). Following IMAC purification of the four fusion proteins, their specific activities were measured, and after that the fusion tag cleavage was performed during overnight dialysis against 20 mM HEPES (pH 8.0), 150 mM NaCl, 10 mM β-ME, 3 mM NaN_3_, 1 mM DTT, and 0.1 mM EDTA in the presence of the respective protease: 3C protease for CBM66-CINV1 and MBP-CINV1, BdSENP for SUMO-CINV1, and thrombin for His_6_-CINV1. The resulting protein preparations were analyzed by size-exclusion сhromatography (SEC).

For preparative-scale purification of CBM66-CINV1, the lysate after sonication was clarified by centrifugation (50,000 × g, 50 min at 4 °C) and loaded on a HisCap 6FF column (Smart-Lifesciences). To obtain highly purified tag-free CINV1, the sample after CBM66 tag removal with 3C protease was further purified by anion-exchange chromatography on a Q HP column using a linear NaCl gradient from 150 to 500 mM (buffer A: 20 mM HEPES, pH 8.0, 10 mM β-ME; buffer B: 20 mM HEPES, pH 8.0, 1000 mM NaCl, 10 mM β-ME). The only difference between the final recombinant CINV1 preparation and the sequence in Uniprot (Q9LQF2) were the three N-terminally located residues GPH which were left after 3C protease cleavage of the tag, making the molecular mass of the final recombinant polypeptide 63.1 kDa. The enzymatic activity of the purified protein was monitored using an alkaline/neutral invertase (A/N-Inv) activity assay, and protein purity was evaluated by SDS-PAGE. To demonstrate the critical role of reducing agents during purification, CINV1 was also purified in the absence of DTT and β-ME in IMAC and anion-exchange chromatography buffers.

Cell lysis and lysate preparation for IMAC purification of nu_Mut_ and CPK3 were performed as described for the preparative-scale purification of CINV1. Following IMAC purification, the His_6_-tag was cleaved with thrombin during overnight dialysis, and the untagged proteins were isolated by subtractive IMAC. The resulting protein preparations were polished using preparative SEC.

### Size-exclusion chromatography

Analytical SEC was performed on a Superdex 200 Increase 5/150 column (Cytiva) equilibrated with SEC buffer (20 mM HEPES, pH 8.0, 300 mM NaCl, 10 mM β-ME, and 3 mM NaN_3_) at a flow rate of 0.45 mL/min. For semi-preparative purification of phospho-rCINV1, rCINV1tr, and nCINV1 Superdex 200 Increase 10/300 GL column (Cytiva) was used at a flow rate of 0.8 mL/min. The elution profiles were monitored by protein absorbance at 280 nm (*A*_280_). Ferritin (Pharmacia), BSA (Serva), and α-lactalbumin (Sigma) were used as MW standards for column calibration and determination of the apparent MW.

### Limited proteolysis with trypsin and chymotrypsin

In order to chop N- and C-termini we applied limited proteolysis by trypsin (Sigma) and chymotrypsin (Merck). The reaction lasted for 1 h at 30 °C in a buffer containing 20 mM HEPES (pH 8.0), 150 mM NaCl, and 2 mM DTT with 1 mg/mL rCINV1 and was terminated by the addition of PMSF. After determining the optimal rCINV1:protease mass ratio (6000:1 for trypsin and 50:1 for chymotrypsin), the resulting rCINV1tr was purified by semi-preparative SEC.

### Thermal shift assay

Thermal stability of the proteins was analyzed by thermofluor assay. Samples (40 μL), prepared in triplicate, contained 2 μM protein in a buffer consisting of 20 mM HEPES (pH 7.5) and 150 mM NaCl. To study the stabilizing effect of the substrate, sucrose was added to a final concentration of 100 mM. To evaluate the effect of other small molecules on thermal stability, we added maltose at a final concentration of 100 mM and glycerol at variable concentrations (20 mM, 100 mM, 3%). ProteOrange (Lumiprobe; Ex 470/15 nm, Em 586/10 nm) was used as the reporting fluorescent dye at a final concentration of 5x. Gradual heating of the samples from 10 °C to 95 °C at a constant heating velocity of 1 °C per minute and concurrent fluorescence monitoring was performed on a QuantStudio 5 Real-Time PCR System (Thermo Fisher Scientific).

### Estimation of free energy of unfolding

To estimate the free energy of unfolding of rCINV1, we prepared protein samples containing 0.25 mg/mL rCINV1 in 20 mM Tris, pH 8.0, 300 mM NaCl, 5 mM β-ME, and 3 mM NaN_3_ with varying concentrations of urea. The samples were incubated for 30 min at 25 °C and applied on native 7.5% polyacrylamide gel (PAAG) to electrophoretically separate aggregated proteins from natively folded ones. Native electrophoresis was performed according to Schaub and Perry as reported previously [25,68]. To examine the effect of small molecules on the unfolding free energy, samples were prepared with sucrose (100 mM) or maltose (100 mM). The gel was documented using Stain-free® technology and the fraction of the folded protein was quantified by densitometry using Image Lab 6.0 software (Bio-Rad). Curve fitting and further data processing were performed in Origin 2018 software.

### Phosphorylation of CINV1 by CPK3 *in vitro*

The phosphorylation assay was conducted at 25 °C for 2 h using a CINV1:CPK3 molar ratio of 10:1 in the reaction buffer containing 15 mM HEPES (pH 8.0), 5 mM MgCl_2_, 1 mM DTT, 2 mM ATP, 0.5 mM CaCl_2_, 10 mM KCl, and 300 mM NaCl. The resulting phospho-rCINV1 preparation was separated from CPK3 by semi-preparative SEC. The efficiency of the phosphorylation reaction was assessed by electrophoretic mobility shift assay using Schaub–Perry native gel electrophoresis and subsequent Pro-Q Diamond (Thermo Fisher Scientific) phosphoprotein gel staining. The number of phosphosites in phospho-rCINV1 was estimated by denaturing gel electrophoresis in 8 M urea (Urea-PAGE) of progressively phosphorylated rCINV1 samples. Urea-PAGE was performed in a 6% PAAG containing 8 M urea using a homogenous 20 mM Tris-glycine buffer system (pH 8.6) for 2 h at constant current of 10 mA and voltage limited to 300 V.

### Enzyme activity assays and kinetic parameter determination

The invertase activity assay was performed in 100 μL in reaction buffer (RB) containing 20 mM HEPES (pH 8.0), 200 mM sucrose, 50 mM KCl, and 1 mM EDTA.

To determine the pH optimum, HEPES pH 8.0 in the RB was replaced with specific buffers to maintain the respective pH values: sodium acetate (pH 5.0), MES (pH 6.0), HEPES (pH 7.0, 7.5, and 8.0), tricine (pH 8.5), glycine (pH 9.0, 9.5, and 10.0), and lysine (pH 11.0). Invertase reaction was performed at 30 °C for 20 min.

The enzyme kinetics of sucrose hydrolysis by CINV1 was measured using an end-point methodology. To obtain the v([S]) curve the sucrose concentration in the RB was varied from 0 to 1000 mM. The reaction was stopped by addition of 150 μL of dinitrosalicylic acid (DNS) reagent (96 mM DNS (Sigma), 0.5 M NaOH, 1 M sodium-potassium tartrate). DNS reduction was developed at 95 °C for 5 min, then the optical absorbance was measured at 540 nm (*A*_540_). To find concentrations of glucose and fructose formed we calibrated the DNS reagent using glucose as a standard.

To study the effect of 14-3-3 on activity, 14-3-3 nu, phi, and nu_Mut_ were added to the samples to a final concentration of 30 µM.

To obtain the v([S]) curve for yeast invertase we obtained a crude invertase preparation. 0.5 g of dry *Saccharomyces cerevisiae* yeasts were dissolved in 10 mL of 20 mM sodium acetate buffer (pH 4.5) (AB buffer). The resulting extract was paper-filtered and centrifuged for 10 min at 21,400 × g and 4 °C. Five microliters of the extract 5-fold diluted with AB buffer were added to 95 μL of the reaction mixture containing AB buffer with 50 mM KCl and sucrose at concentrations varying from 0 to 1000 mM.

A coupled enzyme assay consisting of hexokinase (HK) from yeasts (Boehringer Mannheim GmbH) and glucose-6-phosphate dehydrogenase (G6PDH) from yeasts (Sigma) was chosen as an orthogonal approach to measure the v([S]) curve. CINV1 reaction was performed in standard RB at sucrose concentrations ranging from 0 to 800 mM for 20 min at 30 °C as discussed earlier in this section. The reaction was immediately stopped at 95 °C for 10 min and then cooled down on ice. The reaction products were diluted 20 times in the coupled enzyme assay buffer (20 mM HEPES, pH 8.0; 50 mM KCl; 5 mM MgCl_2_; 2.5 mM ATP; 0.9 mM NADP^+^). Then HK and G6PDH were added in the reaction mix to final concentrations of 2.5 U/mL and 0.5 U/mL, respectively, and incubated for 15 min at 30 °C. After the reaction the samples were centrifuged at 20,000 × g for 2 min and the absorbance of NADPH was measured at 340 nm (*A*_340_). The quantity of produced glucose was calculated using the extinction coefficient 6220 M^-1^ cm^-1^.

The inhibitory action of maltose was analyzed in the coupled enzyme assay. The hydrolysis of 200 mM sucrose was assayed in presence of 0, 50, 100, and 200 mM of maltose. The final concentration of CINV1 was 0.8 uM, incubation was for 40 min at 30 °C.

Fitting of the experimental data was performed in Origin 2018 software using the classical Michaelis-Menten equation, substrate inhibition equation (for yeast invertase kinetics), Hill equation as well as the equation for biphasic kinetics (1) and two-hyperbola model (2):

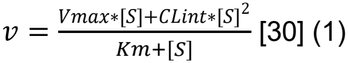

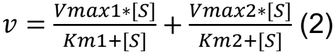

### SEC-MALS

The absolute molecular mass and the oligomeric state of the full-size rCINV1, CPK3-phosphorylated rCINV1, or rCINV1 with proteolytically removed flanking regions (rCINV1tr) were determined using SEC coupled with multi-angle light scattering (SEC-MALS). Proteins were pre-incubated for 20 min at 10 °C in the Vialsampler (G7129A, Agilent) and loaded in 100 μL on a Superose 6 Increase 10/300 column (Cytiva) (rCINV1tr) or on Superdex S200 Increase 10/300 column (Cytiva) (rCINV1 and phospho-rCINV1) operated using an Agilent 1260 Infinity II chromatography system equipped with a 1260 Infinity II WR diode-array detector (G7115A, Agilent), a miniDAWN detector (Wyatt Technology) and a refractometric detector (G7162A, Agilent, operated at 35 °C). A degassed running buffer containing 20 mM Tris-HCl (pH 7.5), 150 mM NaCl, 5 mM β-ME, and 3 mM NaN_3_ was filtered through a 0.1 μm membrane and pumped at a flow rate of 0.8 mL/min. Elution profiles were followed by absorbance at 280 nm, the refractive index, and static light scattering at three angles. All data were collected and processed in Astra 8.0 software (Wyatt Technology) using the refractometric detector as a concentration source (refractive index increment (dn/dc) was equal to 0.185 for each protein) and 250,000 attenuation of the output RI signal. Normalization of the static light scattering signals at different angles detected by miniDAWN was done using a pre-run of a BSA standard (Wyatt). In all experiments, the polydispersity index (*M*_w_/*M*_n_ ratio) was 1.000, confirming the monodispersity of the protein molecules.

### Small-angle X-ray scattering (SAXS)

SAXS data (I(s) versus s, where s = 4πsinθ/λ, 2θ is the scattering angle and λ = 1.033 Å) from the full-size CINV1, CPK3-phosphorylated rCINV1, or rCINV1tr with proteolytically removed flanking regions (four concentrations of each, 0.5-7 mg mL^-1^) were measured at 20 °C at the BL19U2 beamline (SSRF, Shanghai, China) using a Pilatus 1M detector (Dectris) in a batch mode. The buffer contained 20 mM HEPES, 300 mM NaCl, 3% (v/v) glycerol, 2 mM DTT, 0.1 mM EDTA pH 8.0. Samples exhibited no significant radiation damage. Statistically matching frames (exposure time 1 s) for each protein sample at a given concentration were averaged and buffer subtracted to produce the SAXS profile, which was then extrapolated to zero concentration based on the concentration series measured, to produce a final representative SAXS profile for each protein for further analysis in PRIMUS [69]. CRYSOL [44] was used for calculating theoretical SAXS profiles, fitting, and validation. CORAL [69] was used for modeling the flanking regions in the full-size CINV1 construct (554 residues in total, including the GPH sequence on the N-terminus) based on the hexameric CINV1 core structure (residues 86-534) predicted by AlphaFold 3 [26]. The crystallographic hexamer model (PDB 6TTJ [10]) contained a few gaps in loops and β-hairpins in each polypeptide chain, and was replaced by a well superimposable AlphaFold 3-modeled structure for the hexameric core. The flanking regions reproducibly contained two separated short α-helices (residues 26-31 and residues 45-54) in AlphaFold 3-derived models, therefore these α-helices were preserved during modeling. Alternatively, we used RANCH to build a pool of 10,000 structural models of CINV1 with the fixed hexameric core (residues 84-534) and flexible flanking regions including the short α-helices indicated above and broadly sampling conformational space around the core, FFMAKER to calculate scattering of these models individually, and the genetic algorithm GAJOE to select minimal ensembles whose combined calculated scattering would provide minimal discrepancy with the corresponding SAXS curve for the full-size rCINV1 [43]. *R*_g_ values of the selected models were compared with those in the pool, and with the average *R*_g_ of the models predicted by AlphaFold 3. For validation, we calculated individual fits for each RANCH-derived model within the pool. The same pool of full-size 10,000 hexamer conformers was used to calculate fits to the SAXS profile obtained for phospho-rCINV1 and to find best-fitting models. Truncated rCINV1 representing the hexameric core (rCINV1tr) was analyzed by fitting the data for the proteolytic CINV1 core with the corresponding structural model predicted by AlphaFold 3, or by crystallographic hexamers of AtCINV1 (PDB 6TTJ) or AvInvA (PDB 5GOR). Additionally, we calculated *ab initio* molecular envelope for this protein variant using DAMMIF [41]. To this end, the SAXS profile for rCINV1tr was used to calculate 20 parallel envelope reconstructions without imposing symmetry, which were then spatially aligned and averaged using DAMAVER and analyzed by DAMFILT to gain an average representation of the particle shape, volume, and density. The quality of fits was assessed by χ^2^ criterion. Basic particle parameters (*R*_g_, *R*_max_ and *M*_w_) were determined in PRIMUS [69] based solely on the experimental SAXS profiles. For each protein, the average *M*_w_ value of four independent methods (Qp, MoW, Vc, Size_Shape) implemented in ATSAS 3.2.1 [70] was presented and compared.

## Data availability

Structural models and SAXS data were deposited with SASBDB under the project title “Structural modeling of *Arabidopsis thaliana* invertase CINV1 in solution”. All other data associated with the study are available within the article and Supplementary Information.

## Acknowledgements

We are grateful to Dr. Yury L. Ryzhykau (MIPT) for help with SAXS data collection, Ruslan A. Oganov for hexokinase (HK) and glucose-6-phosphate dehydrogenase (G6PDH) for the coupled enzyme assay, Dr. Andrey N. Kniazev (All-Russia Research Institute of Agricultural Biotechnology) for *A. thaliana* ecotype Columbia-0 seeds. This work was partially supported by the Ministry of Science and Higher Education of the Russian Federation (I.A.S., N.N.S.). Sanger DNA sequencing, SEC-MALS, and MALDI measurements were done at the Shared-Access Equipment Centre “Industrial Biotechnology’’ of the Federal Research Center “Fundamentals of Biotechnology” of the Russian Academy of Sciences.

## Author contributions

Conceptualization I.A.S., N.N.S.; Formal analysis M.K.V., I.A.S., N.N.S.; Funding acquisition N.N.S.; Investigation M.K.V., I.A.S., A.V.V., N.N.S.; Methodology M.K.V., I.A.S., N.N.S.; Project administration N.N.S.; Resources M.K.V., I.A.S., N.N.S.; Supervision N.N.S.; Validation M.K.V., I.A.S., A.V.V., N.N.S.; Visualization M.K.V., I.A.S., N.N.S.; Writing – original draft M.K.V., I.A.S., N.N.S.; Writing – review & editing I.A.S., N.N.S.

## Supplementary Information

**Supplementary Table S1.**
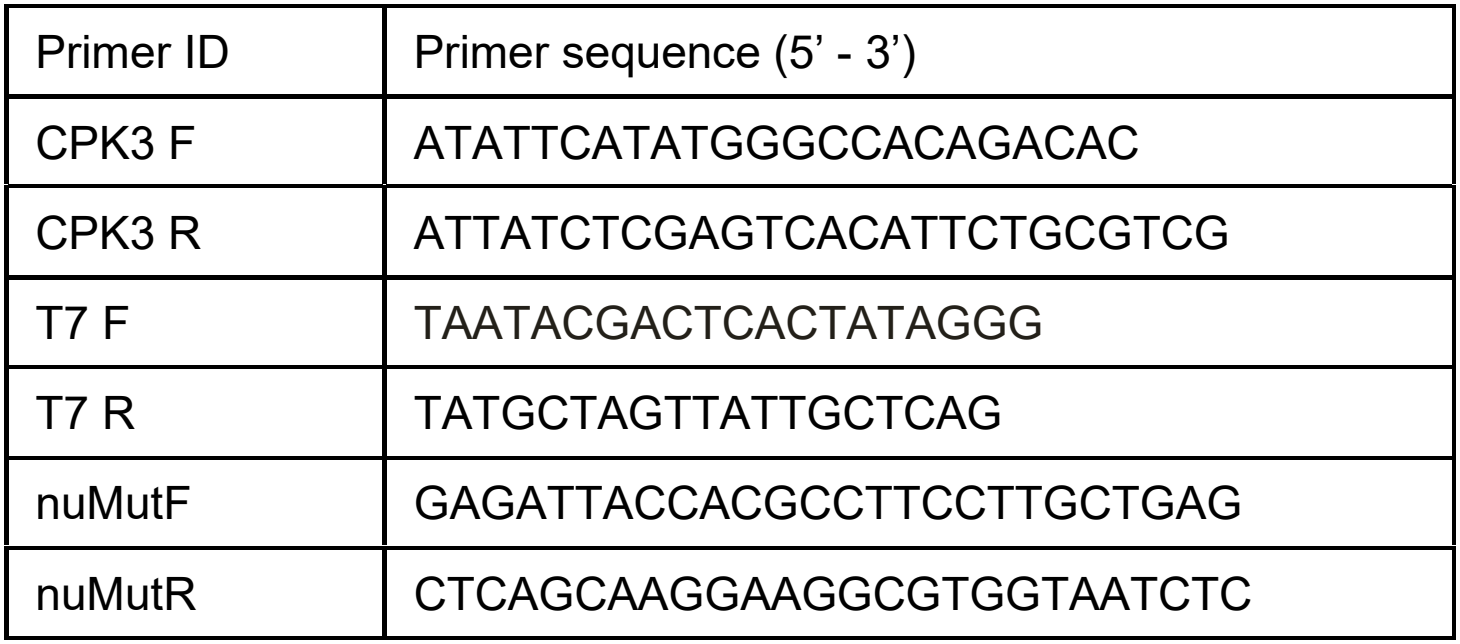
Primers used in the study.

### Supplementary Figures

**Fig. S1.**
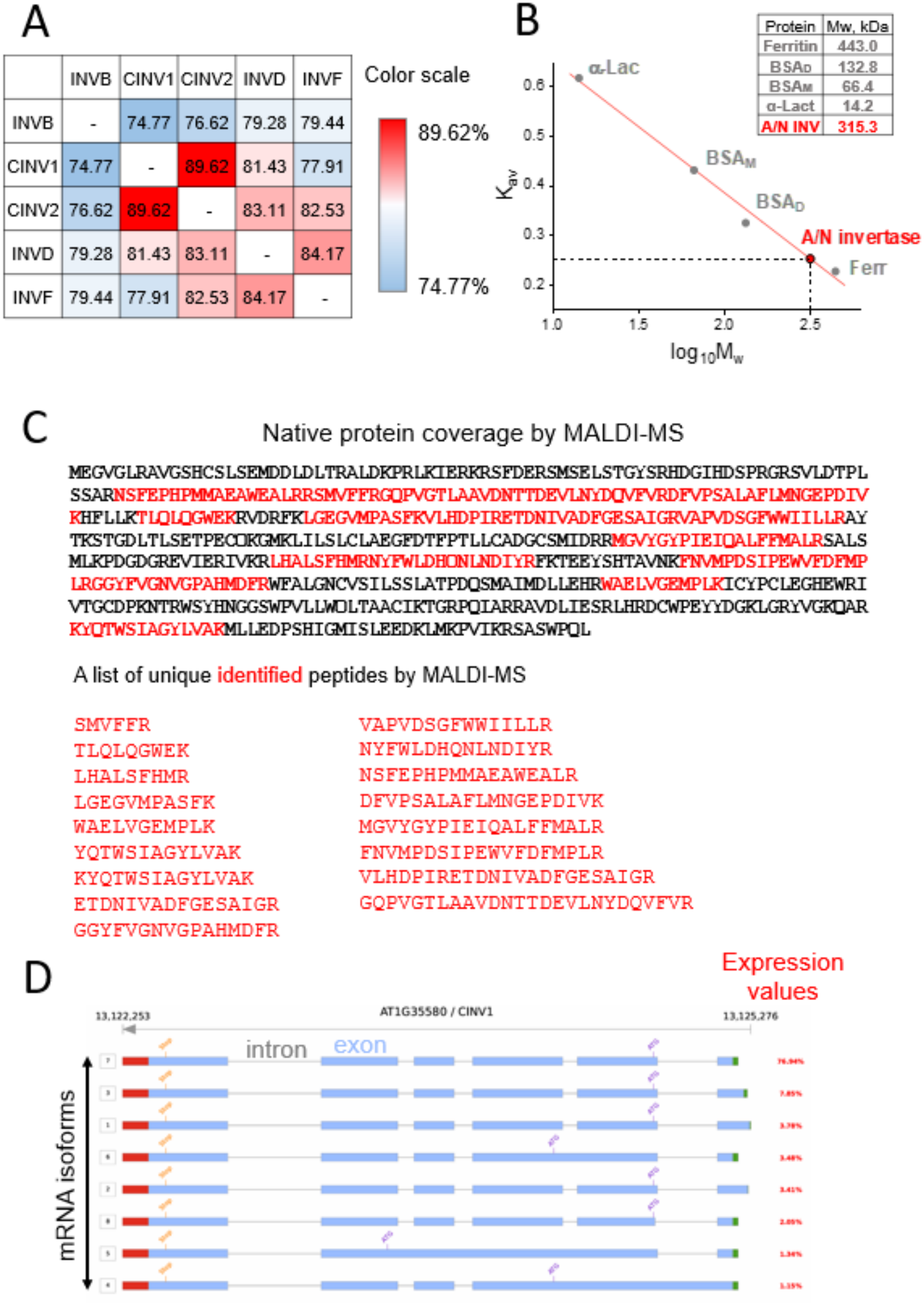
Identification of native CINV1 in *A. thaliana* roots. **A**. Sequence identity matrix for the five cytosolic invertases of *A. thaliana*. **B**. Determination of the apparent molecular weight (MW) of native CINV1 invertase from *A. thaliana* roots. Сolumn calibration was performed using standard proteins, the A/N invertase activity peak corresponded to an approximate MW of 315.3 kDa. **C**. Native CINV1 coverage obtained by MALDI-MS with a list of identified peptides. **D**. CINV1 mRNA isoforms in *A. thaliana*. Data are presented from iTRAVA database (https://t2e.online/splicing_database/), which contains assembled mRNA isoforms and are relatively quantified according to the data obtained by Oxford Nanopore Technology (ONT).

**Fig. S2.**
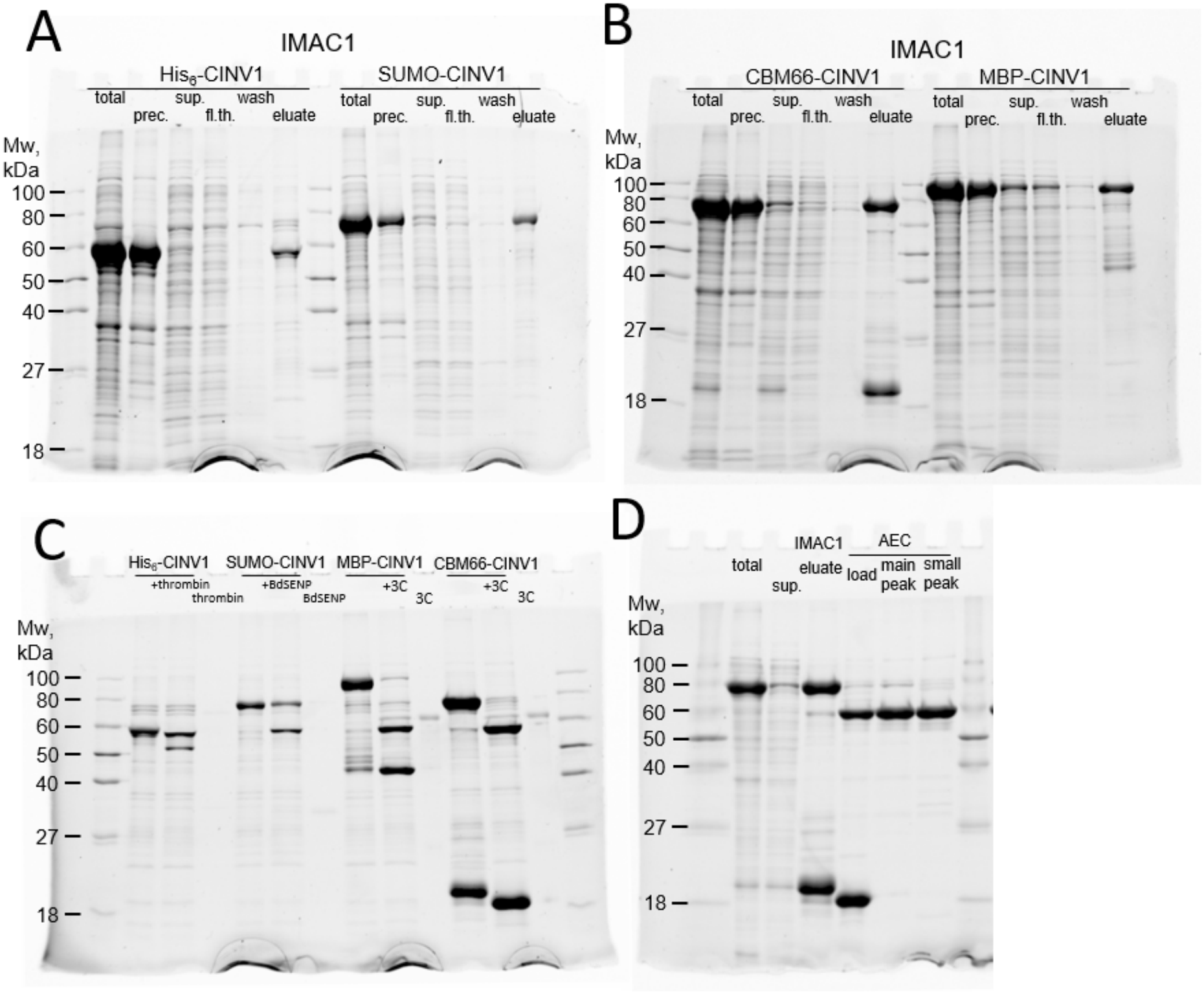
SDS-PAGE analysis of the four CINV1 fusion constructs after IMAC purification in small-scale and CBM66-CINV1 after preparative scale IMAC and AEC purification. **A**. SDS-PAGE of IMAC fractions of His_6_-CINV1 and SUMO-CINV1. **B**. SDS-PAGE of IMAC fractions of CBM66-CINV1 and MBP-CINV1. **C**. SDS-PAGE analysis of cleavage of the affinity tags and fusion partners by specific proteases (3C, thrombin, BdSENP). **D**. SDS-PAGE analysis of the key steps in the preparative purification of the CBM66-CINV1 fusion and CINV1.

**Fig. S3.**
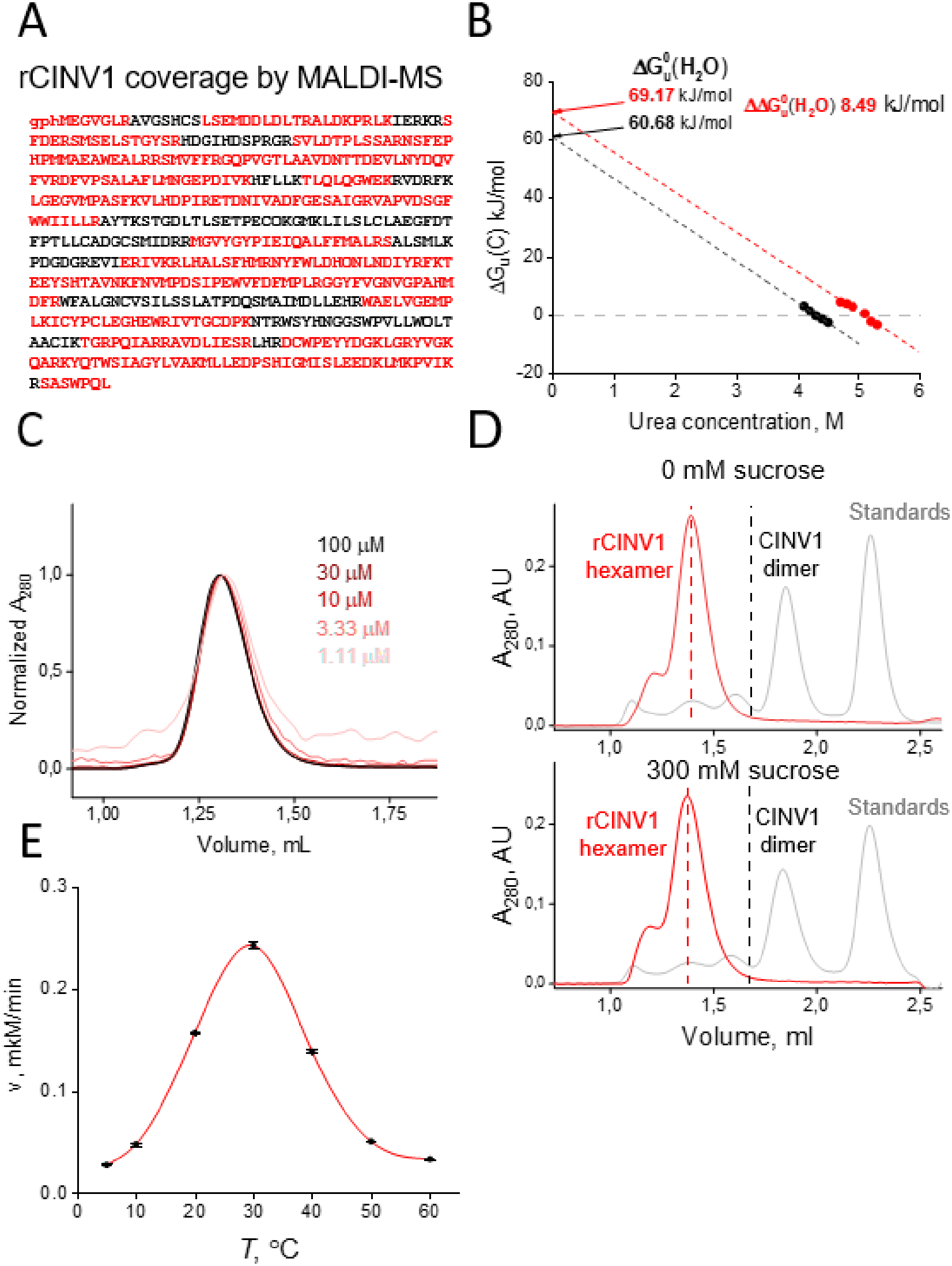
**A**. Recombinant CINV1 coverage obtained by MALDI-MS. **B**. Stabilization of rCINV1 by sucrose results in a drop of free energy ∼8.5 kJ/mol as determined by denaturation in stepwise increasing urea concentrations upon native gel-electrophoresis. **C**. SEC analysis of gradually diluted rCINV1 showing the preservation of the hexameric peak upon concentrations of 1.11 μM. **D.** SEC profile of rCINV1 (∼40 μM) in the absence and presence of sucrose; the dashed line indicates the calculated elution volume for rCINV1 oligomers. **E**. Temperature optimum of rCINV1. Data represent mean ± SD (*n*=3).

**Fig. S4.**
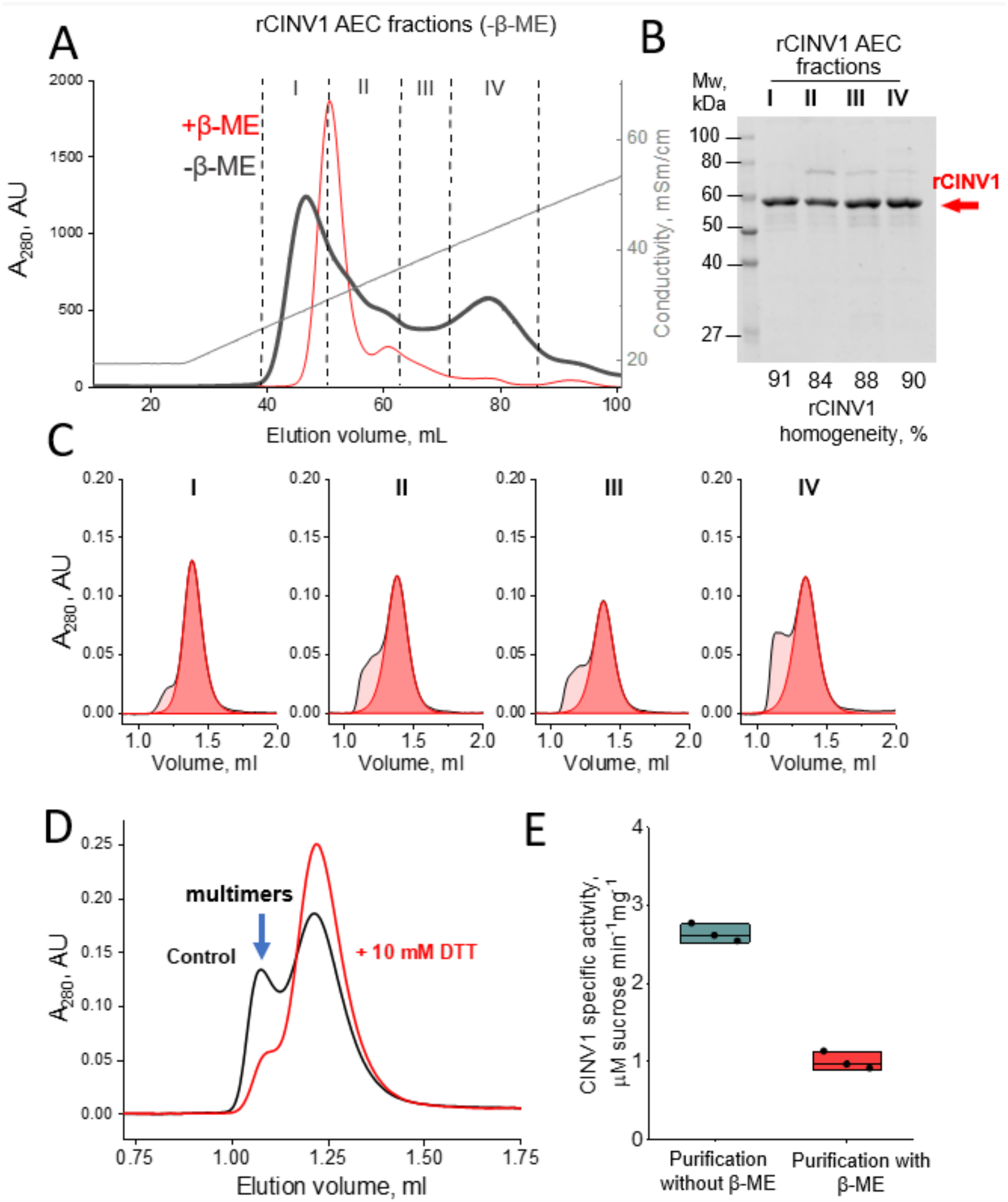
Purification of rCINV1 without reducing agents (RA). **A**. AEC elution profile of rCINV1 without RA compared to the elution profile with 10 mM β-mercaptoethanol (β-ME) added to the buffers. Note the complex elution profile in the preparation without RA, possibly indicating a number of partially oxidised or crosslinked molecular forms. **B**. SDS-PAGE of the IEC fractions. **C**. Analytical SEC elution profiles of the AEC fractions **D**. Analytical SEC elution profile of rCINV1 preparation, obtained without reducing agents, without additives and after reduction with 10 mM dithiothreitol (DTT). Note the lowering of the multimer peak after the sample reduction. **E**. Invertase activity after rCINV1 purification with and without 10 mM β-ME. Box plot shows mean ± SD (*n*=3), the median is represented by the central line.

**Fig. S5.**
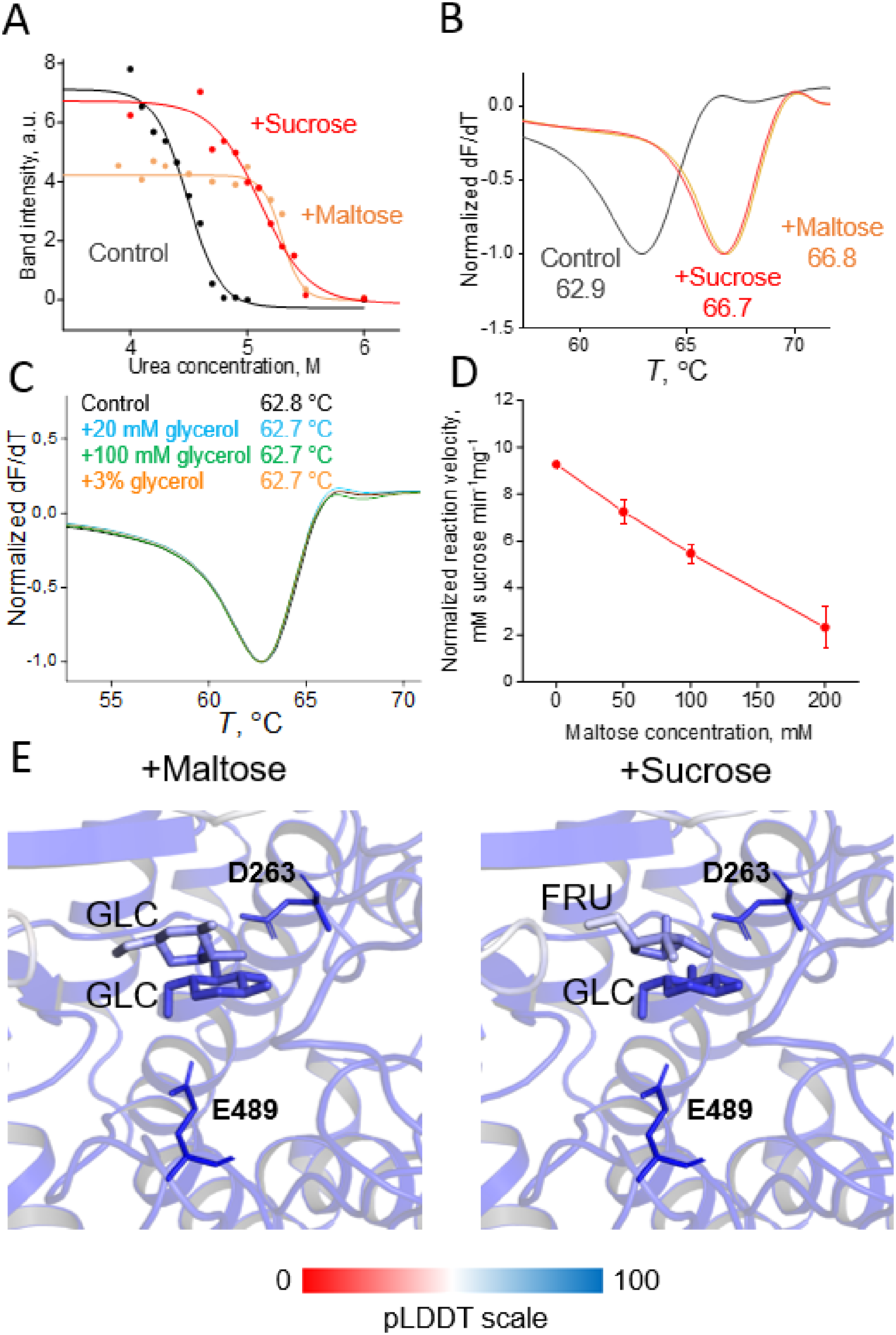
CINV1 is able to bind maltose. **A**. Stabilization of rCINV1 by maltose as analyzed by native PAGE of protein samples with increasing urea concentration. Note the stabilizing effect of maltose is close to the effect of sucrose. **B**. Thermal shift assay of CINV1 in complex with maltose and sucrose, indicating nearly identical stabilization of the protein by the two disaccharides. **C**. Thermal shift assay of CINV1 with glycerol, indicating lack of binding-induced stabilization. **D**. Inhibitory effect of maltose on rCINV1. Data represent mean ± SD (*n*=3). **E**. Comparison CINV1 active site occupied with maltose or sucrose as modelled by AlphaFold 3.

**Fig. S6.**
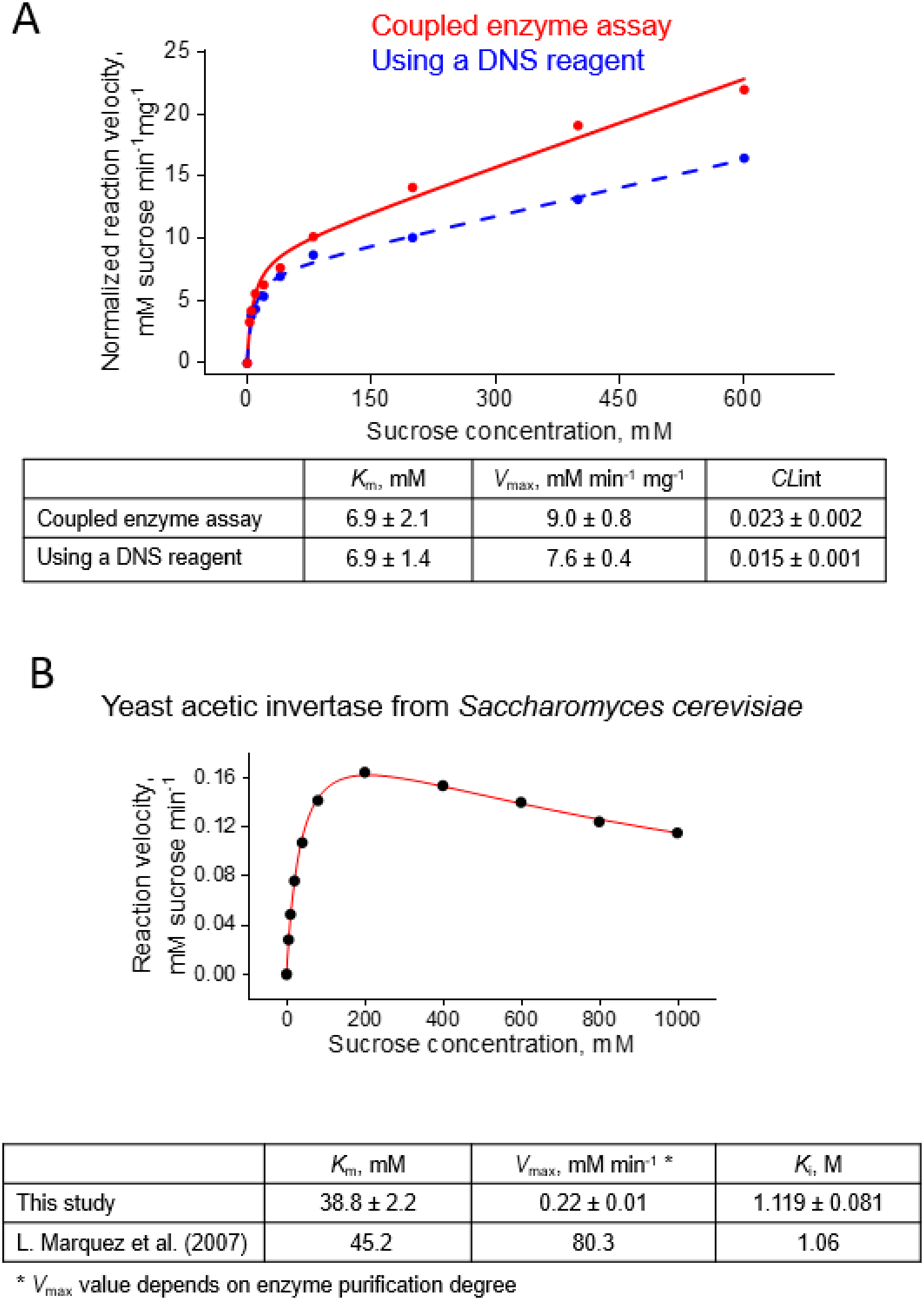
**A**. v([S]) curve obtained by a coupled enzyme reaction method compared to the curve obtained by the DNS method. Note the preservation of biphasic kinetics of CINV1 in both methods. **B**. Analysis of kinetic properties of yeast invertase in crude preparation fitted with a substrate inhibition curve and comparison of the obtained *K*_m_ and *K*_i_ parameters with previously reported values [31].

**Fig. S7.**
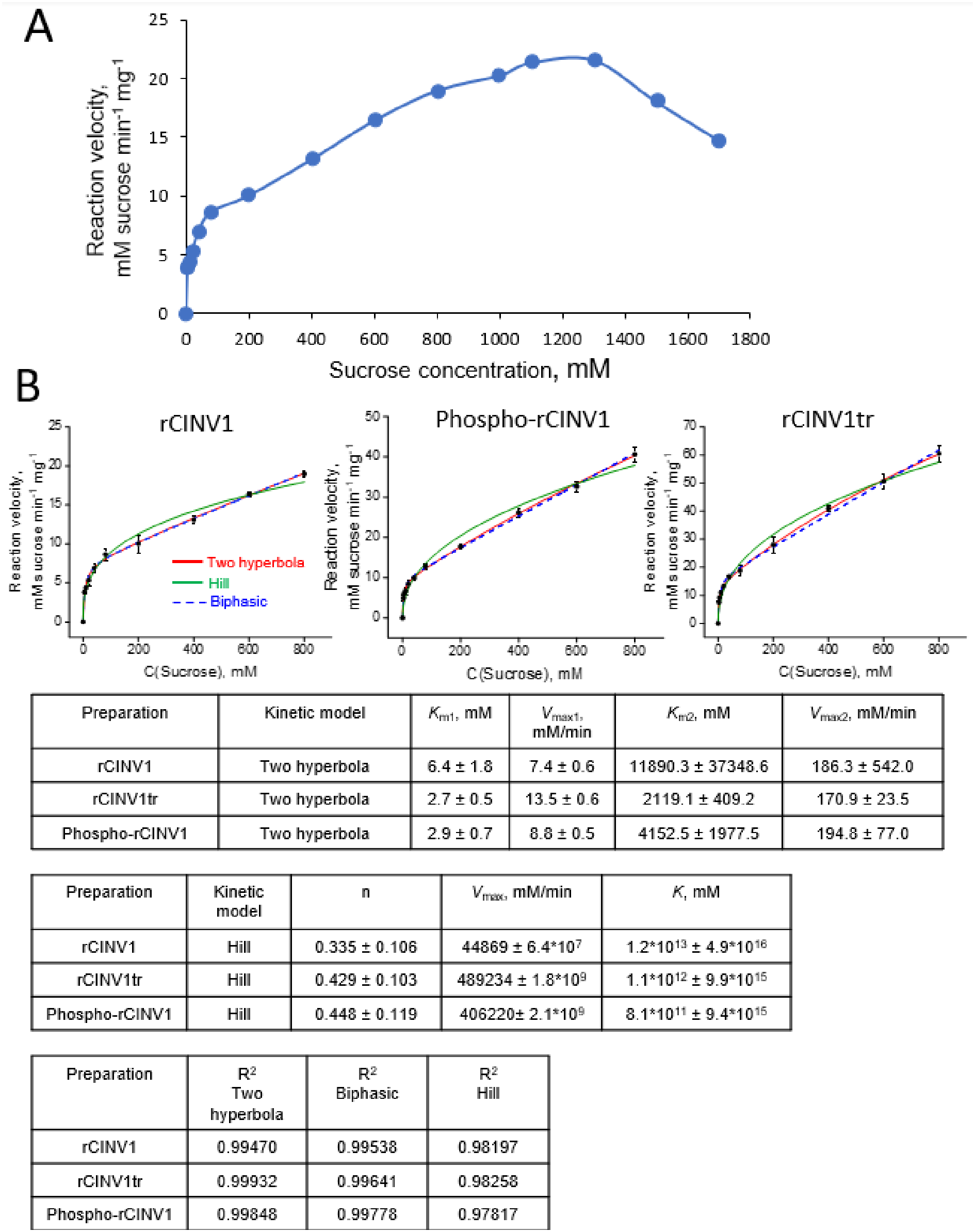
**A**. v([S]) dependency of rCINV1 measured at sucrose concentrations in the range of 0-1700 mM. **B**. Fitting of the kinetic data of rCINV1, rCINV1tr and phospho-rCINV1 with two-hyperbola and Hill equations, compared to fitting of the same data with the biphasic equation. Data represent mean ± SD (*n*=3).

**Fig. S8.**
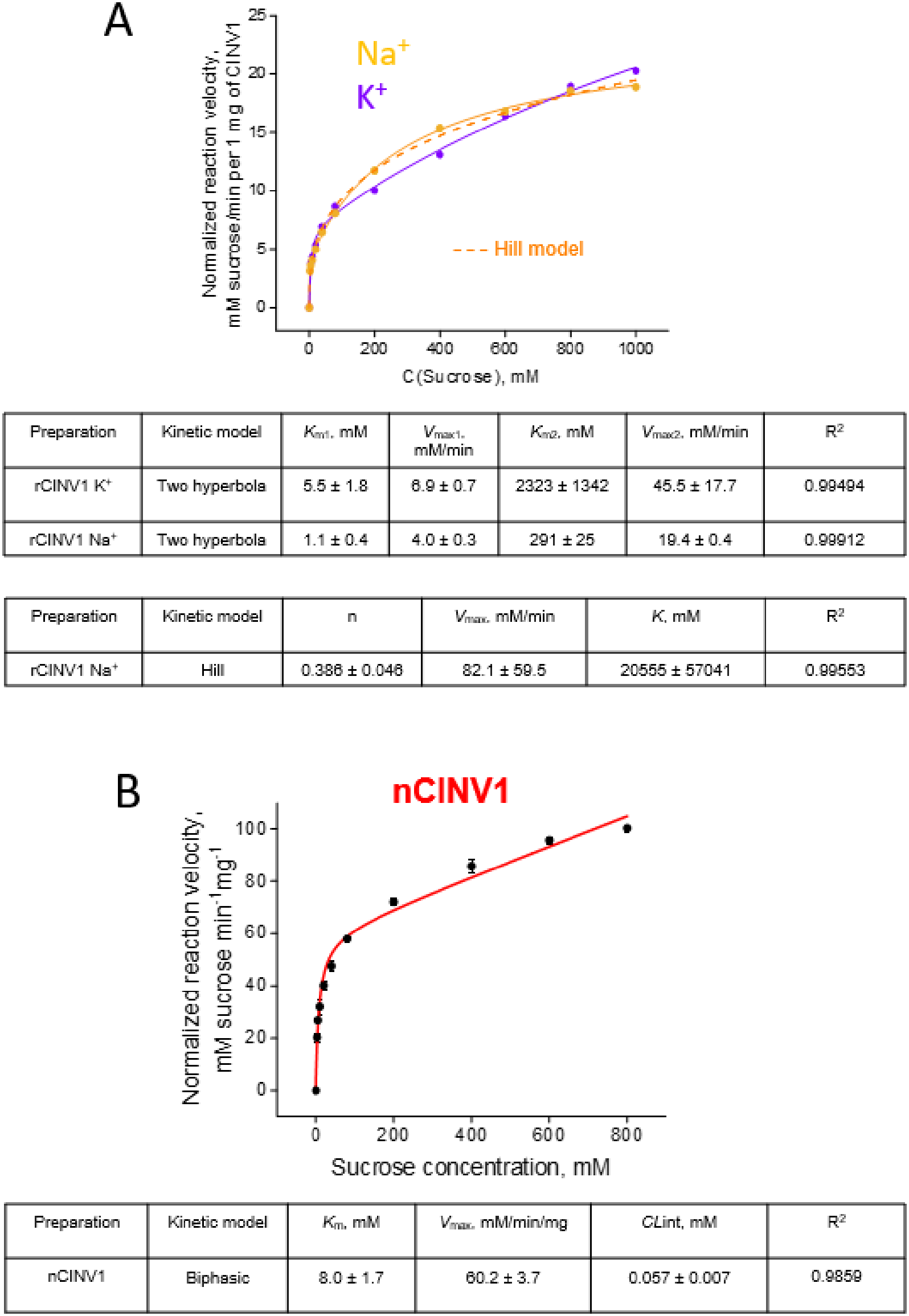
**A**. rCINV1 v([S]) curves obtained in standard reaction buffer containing 50 mM KCl (“K^+^”) or 50 mM NaCl (“Na^+^”). The curves were fitted with a two-hyperbola model, the parameters and statistics are shown. Additionally the v([S]) curve in conditions with NaCl (“Na^+^”) was fitted with a Hill equation. **B**. Fitting of the kinetic data of nCINV1 with the biphasic equation. Data represent mean ± SD (*n*=3).

**Fig. S9.**
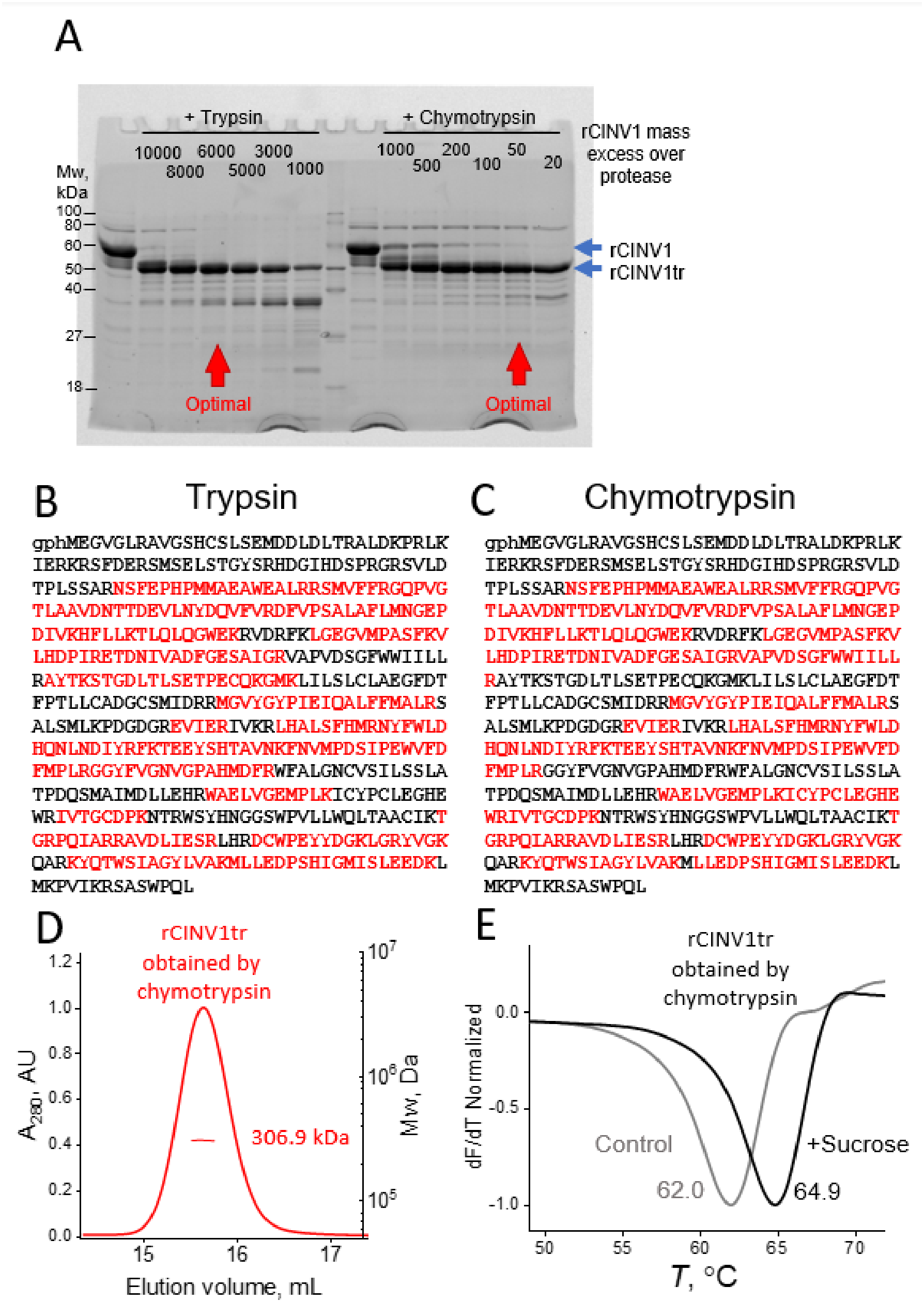
**A**. Analytical proteolysis of rCINV1 with trypsin or chymotrypsin. **B, C**. MALDI-MS coverage of the trypsinolyzed (**B**) and the chymotrypsinolyzed (**C**) preparations of truncated rCINV1. **D**. SEC-MALS analysis of rCINV1tr obtained by limited chymotrypsinolysis. **E**. Thermal shift assay of rCINV1tr obtained by limited chymotrypsinolysis in complex with sucrose.

**Fig. S10.**
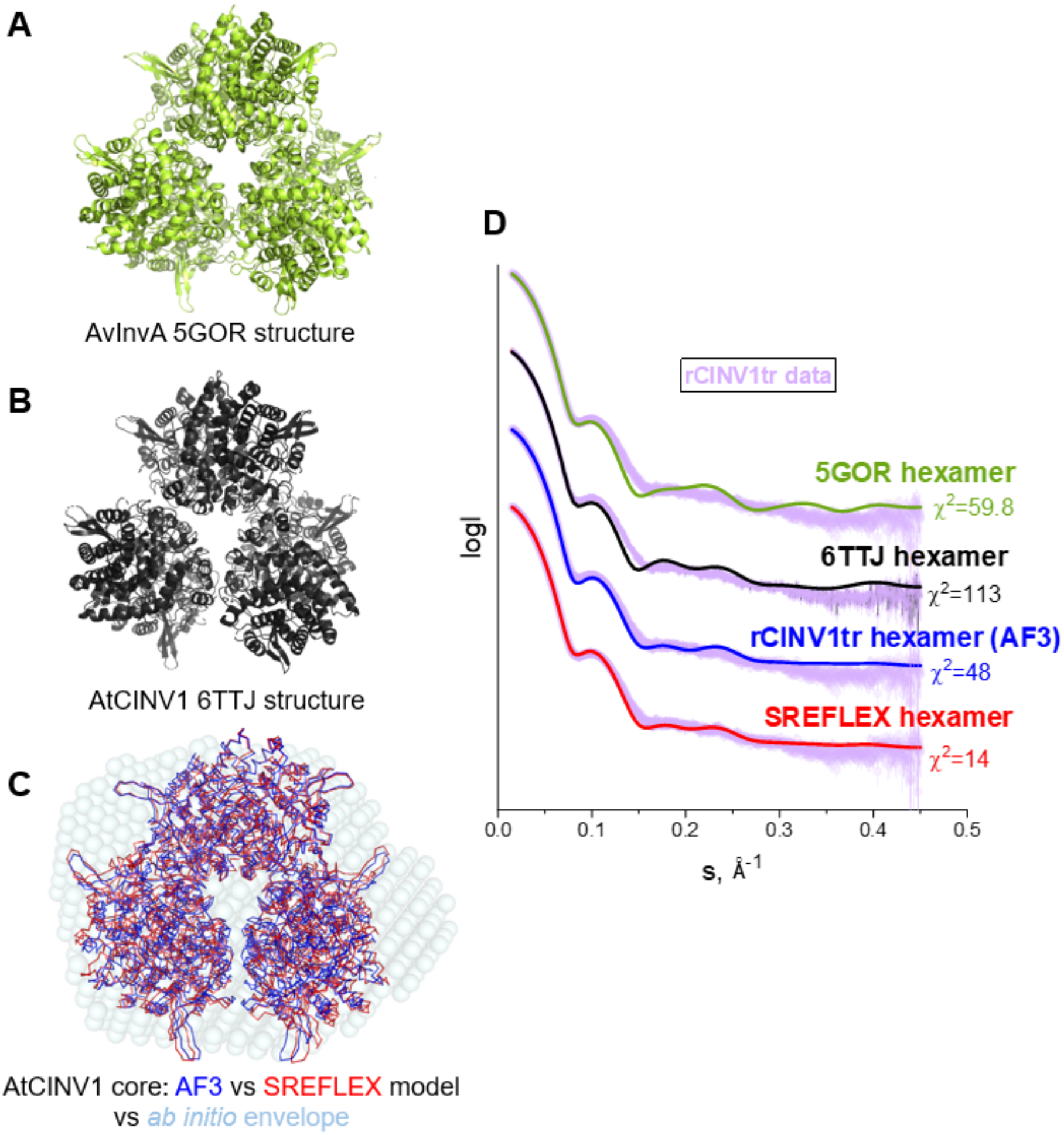
Validation of the hexameric core CINV1 structure in solution. **A-B**. Crystal structures of Anabaena variabilis InvA and *A. thaliana* CINV1 hexamers. **C**. Overlay of the AlphaFold 3 model of the *A. thaliana* CINV1 core hexamer with the SREFLEX model obtained by normal mode movements of the AlphaFold 3 model. The two atomistic models are superimposed with the *ab initio* molecular envelope calculated by DAMMIF (semitransparent spheres). **D**. SAXS profile of rCINV1tr approximated by the two crystal structures, the AlphaFold 3 model of the AtCINV1 core (residues 77-536) or the SREFLEX model. Quality of fits is demonstrated by χ^2^ values.

**Fig. S11.**
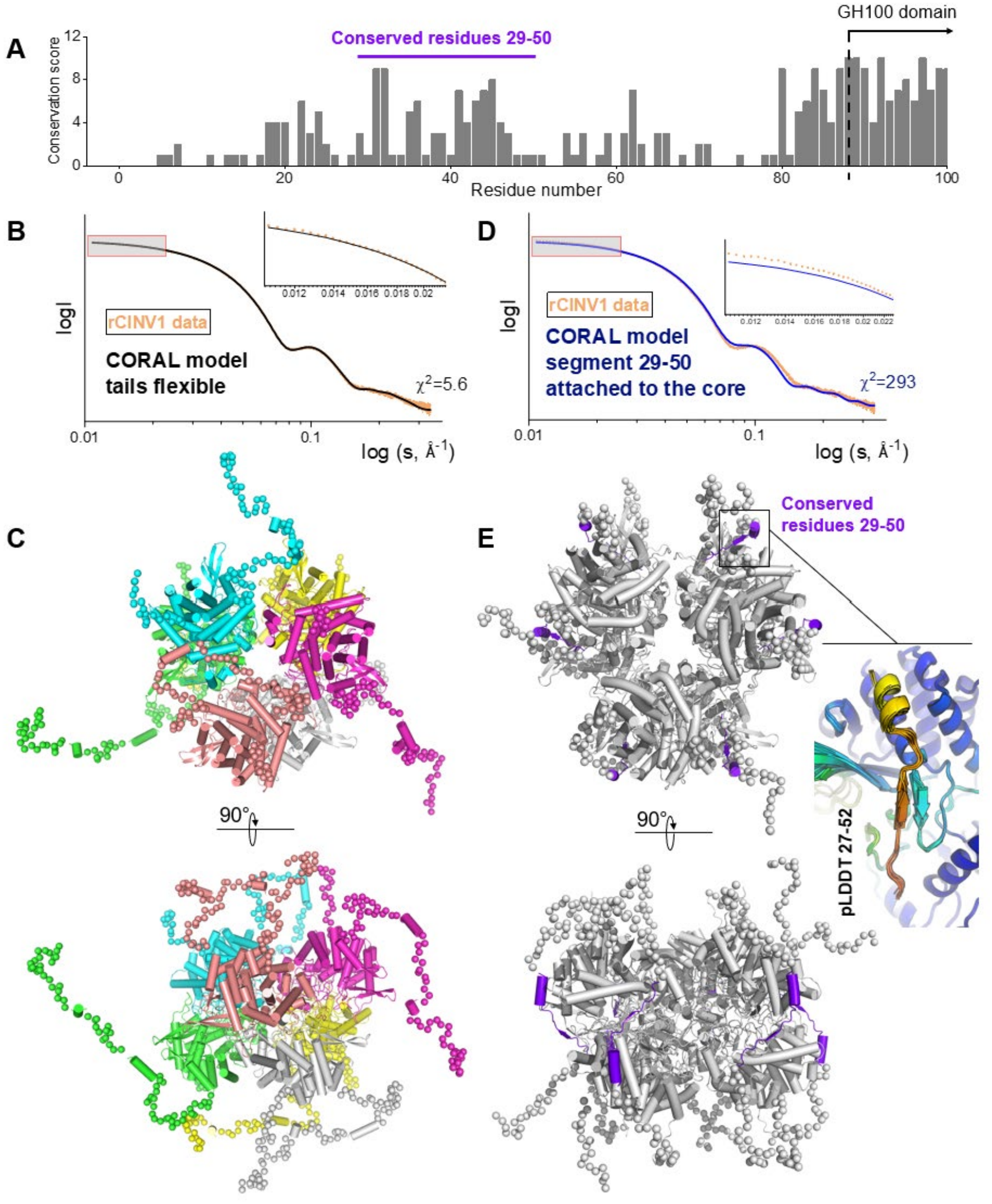
Modeling of the full-size rCINV1 conformation by CORAL. **A**. A diagram showing the conservativity of the N-terminus in cytosolic invertases including rCINV1. Violet bar shows the most conserved segment spanning residues 29-50 considered in the modeling. Conservation score is based on similarity of amino acid sidechain properties as calculated in JalView [38]. **B**. SAXS profile for full-size rCINV1 approximated by a CORAL model with flexible termini containing two short helices. **C**. Atomistic CORAL-derived model for which the fit is presented in panel B, shown in two orthogonal views. **D**. SAXS profile for full-size rCINV1 fitted by a full-size flexible CORAL model with the conserved segment 29-50 anchored in the hexameric core. **E**. Atomistic CORAL-derived model with the anchored segment 29-50. Closeup view shows the possible interface between the segment 29-50 and one of the six rCINV1tr subunits predicted by AlphaFold 3. This view is colored by pLDDT scores according to the standard color scale (the range of pLDDT values for the segment is 27-52).

**Fig. S12.**
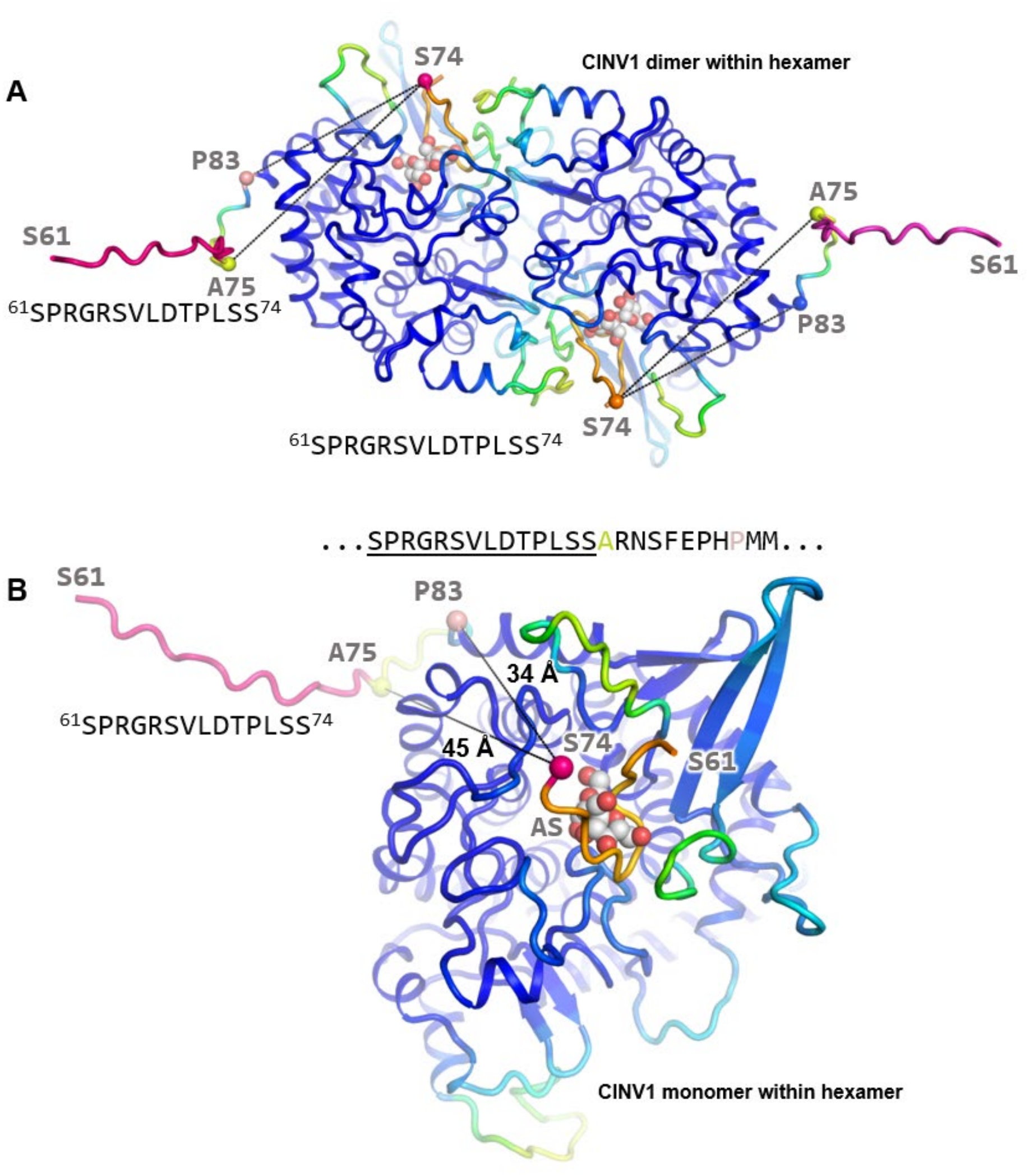
AlphaFold 3 model of the imaginary complex between the motif-16 (residues 61-74) and the extended rCINV1 core (residues 61-536). The motif-16 residues in-cis are shown by magenta. The isolated motif-16 docked into the active site of rCINV1 in-trans by co-folding in AlphaFold 3 and the rest of the models are colored according to the standard pLDDT color scale. rCINV1 dimer (**A**) or monomer (**B**) within the hexamer showing the location of the two active sites and the motif-16 segments in-cis and in-trans. The active sites are marked with sucrose (white spheres, heteroatom coloring) by superposing the AlphaFold 3 predicted structure with the hexamer of InvA co-crystallized with sucrose (5GOP [9]). Distances between the Cα atoms of Ser74 and Ala75 or Pro83 are shown in Å. Note that, although binding of the motif-16 peptide to the rCINV1 active site is possible, sterical hindrances prevent binding of this segment in-cis.

**Fig. S13.**
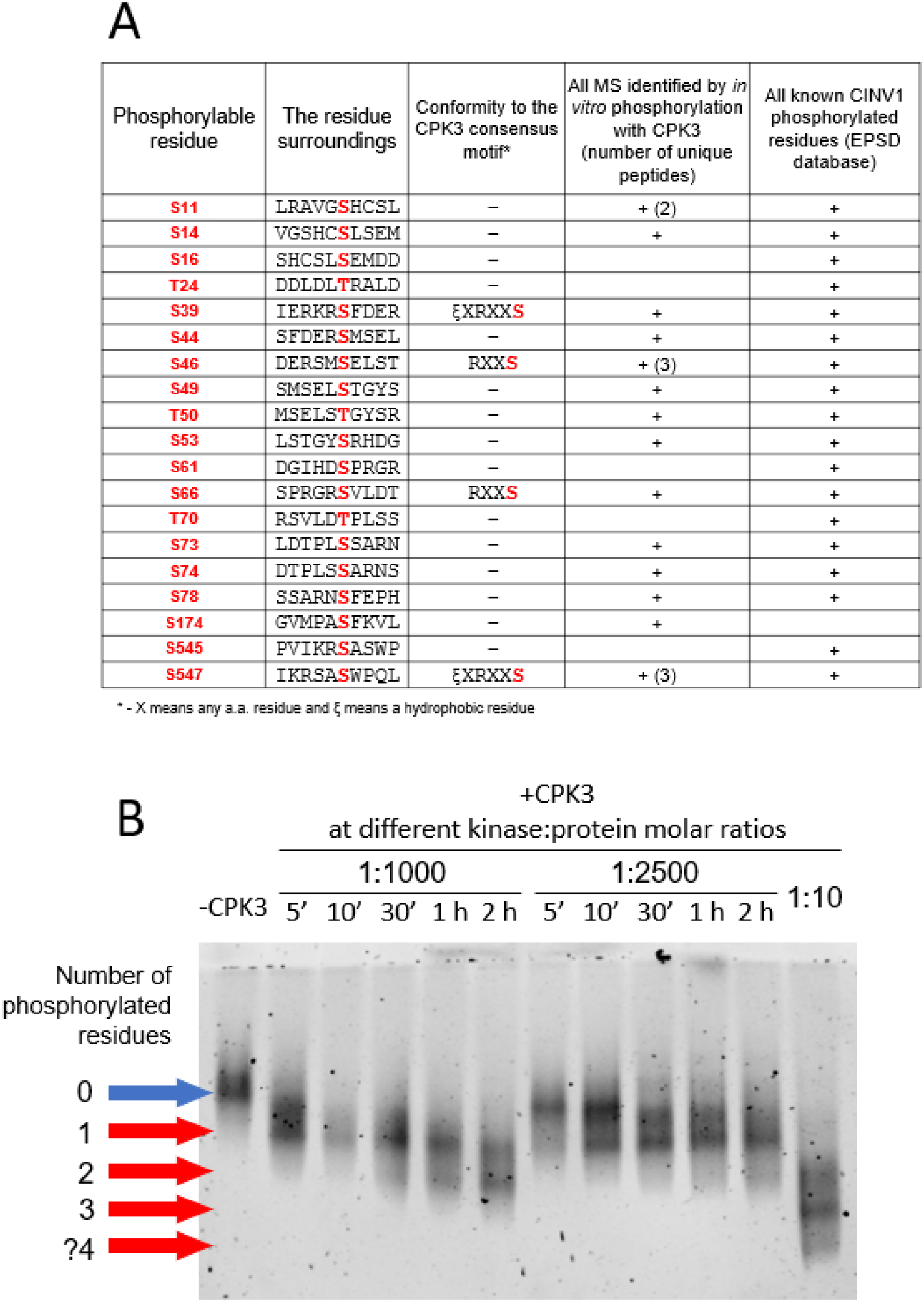
**A**. All CINV1 phosphorylated residues identified by ESI-MS/MS compared with all known *in vivo* phosphosites from the EPSD database [71]. The conformity of the phosphosite surroundings to the CPK3 consensus motif [45] is also provided. **B**. Denaturing gel electrophoresis in 8 M urea of rCINV1 progressively phosphorylated with CPK3. In these conditions rCINV1 hexamer is dissociated to monomers. Possible number of phosphosites, providing discrete shifts on the gel, are indicated.

**Fig. S14.**
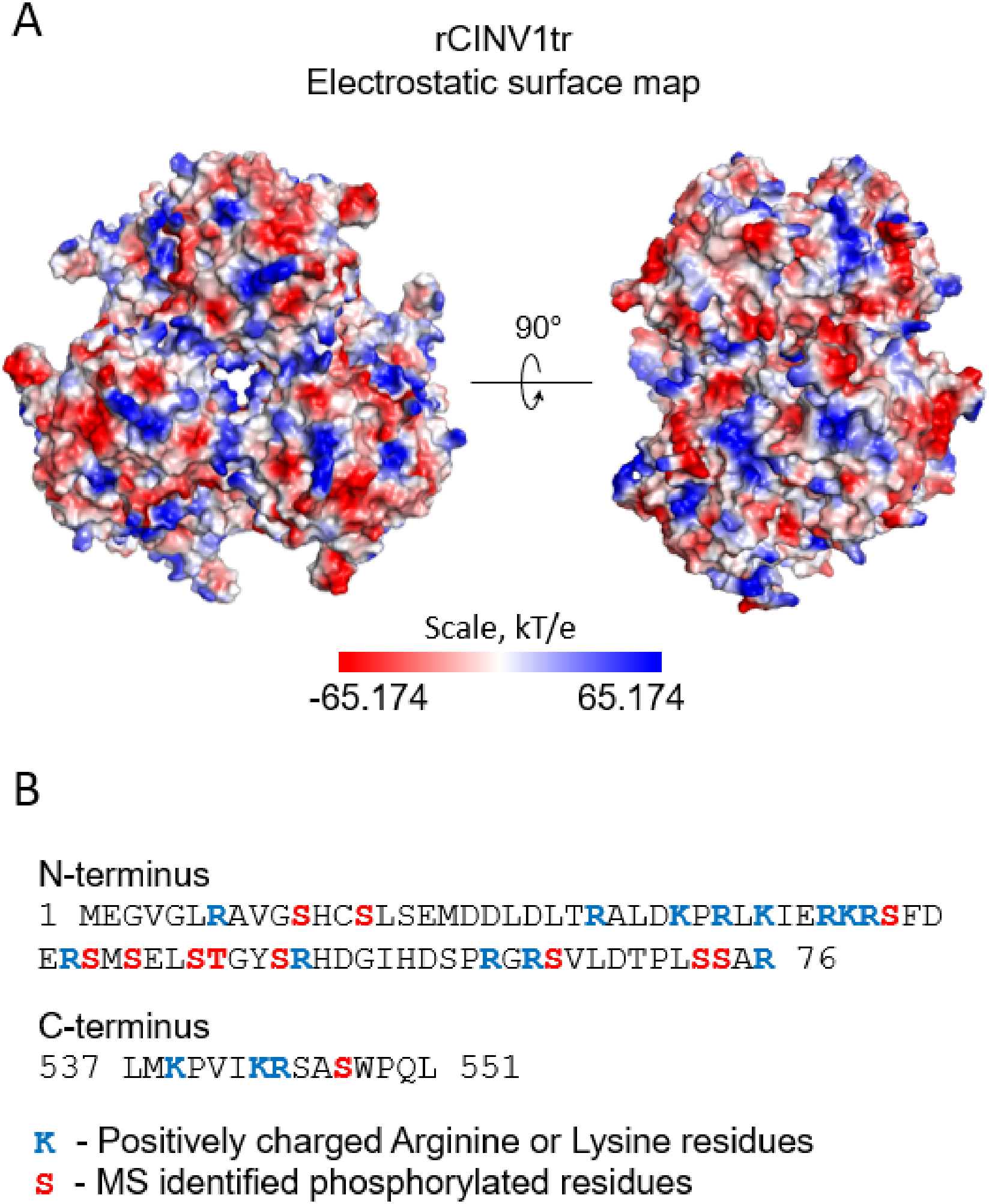
Possible electrostatic interactions in phosphorylated CINV1. **A**. Distribution of the electrostatic potentials on the surface of the CINV1 hexamer as calculated by the APBS tool in PyMol. The color scale is shown below. **B**. N-terminus of CINV1 showing the positions of Arg and Lys residues and the sites observed in phosphorylated state according to LC-MS analysis. Note that pairs of the oppositely charged residues are capable of forming strong charge clamps rigidifying the unstructured region.

**Fig. S15.**
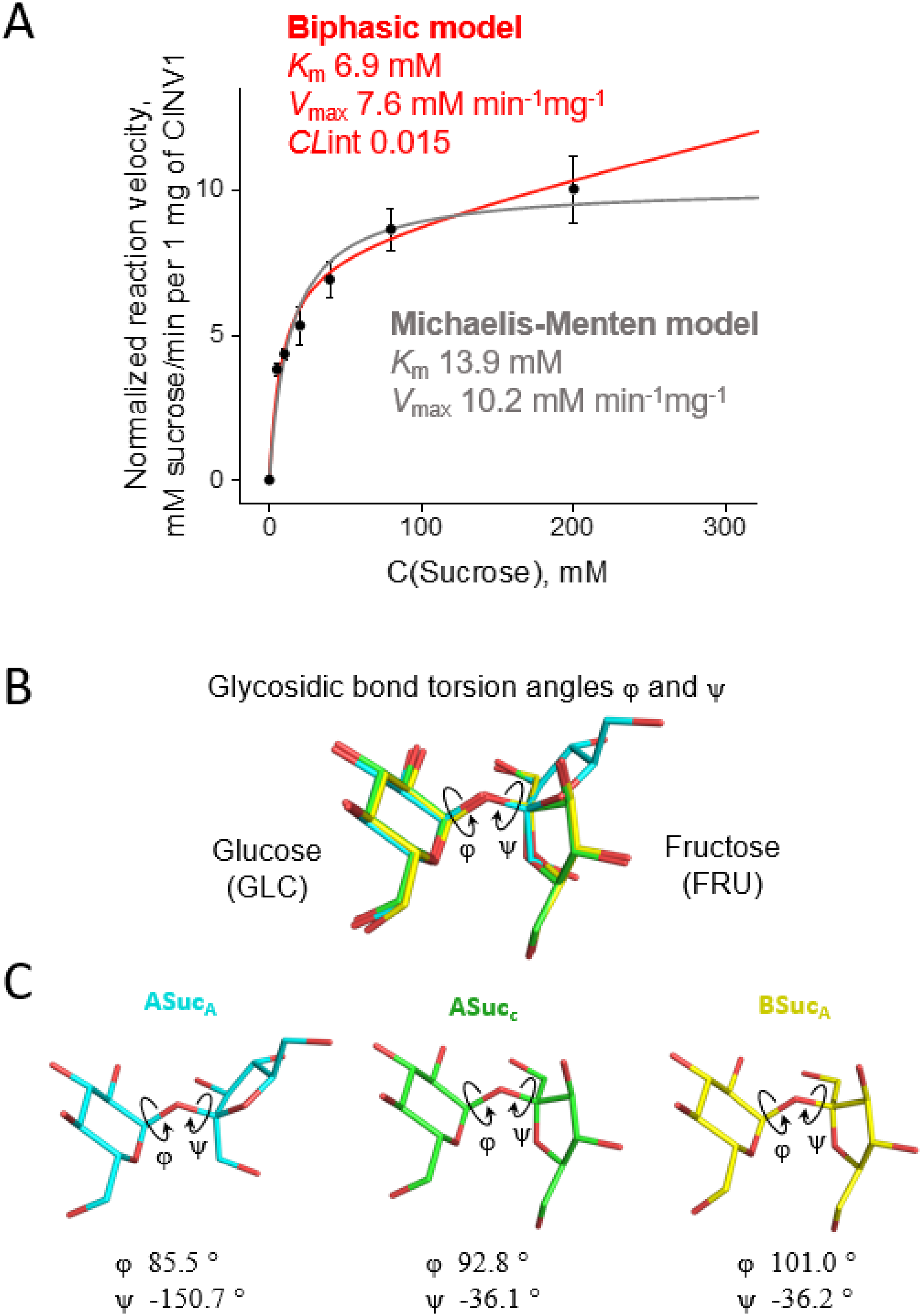
**A**. Fitting of the rCINV1 kinetic data in the range of 0-200 mM sucrose with Michaelis-Menten and biphasic models. Note the similarity of the curves below 200 mM sucrose. **B**. Conformations of sucrose in the active sites of InvA (chain A (ASuc_A_) and chain C (ASuc_C_)) and InvB (chain A (BSuc_A_)). Overlay of the sucrose conformations obtained by alignment of InvA chain A, chain C (PDB: 5GOP) and InvB chain B (PDB: 5Z74). **C**. The three sucrose conformations are shown separately and respective torsion angles are shown. φ torsion angle was calculated as the dihedral angle formed by the four atoms O5g-C1g-O1-C2f, ψ torsion angle was calculated as the dihedral angle formed by the four atoms C1g-O1-C2f-O5f (indexes f or g mean the atom belongs to the fructose or glucose moiety).

**Fig. S16.**
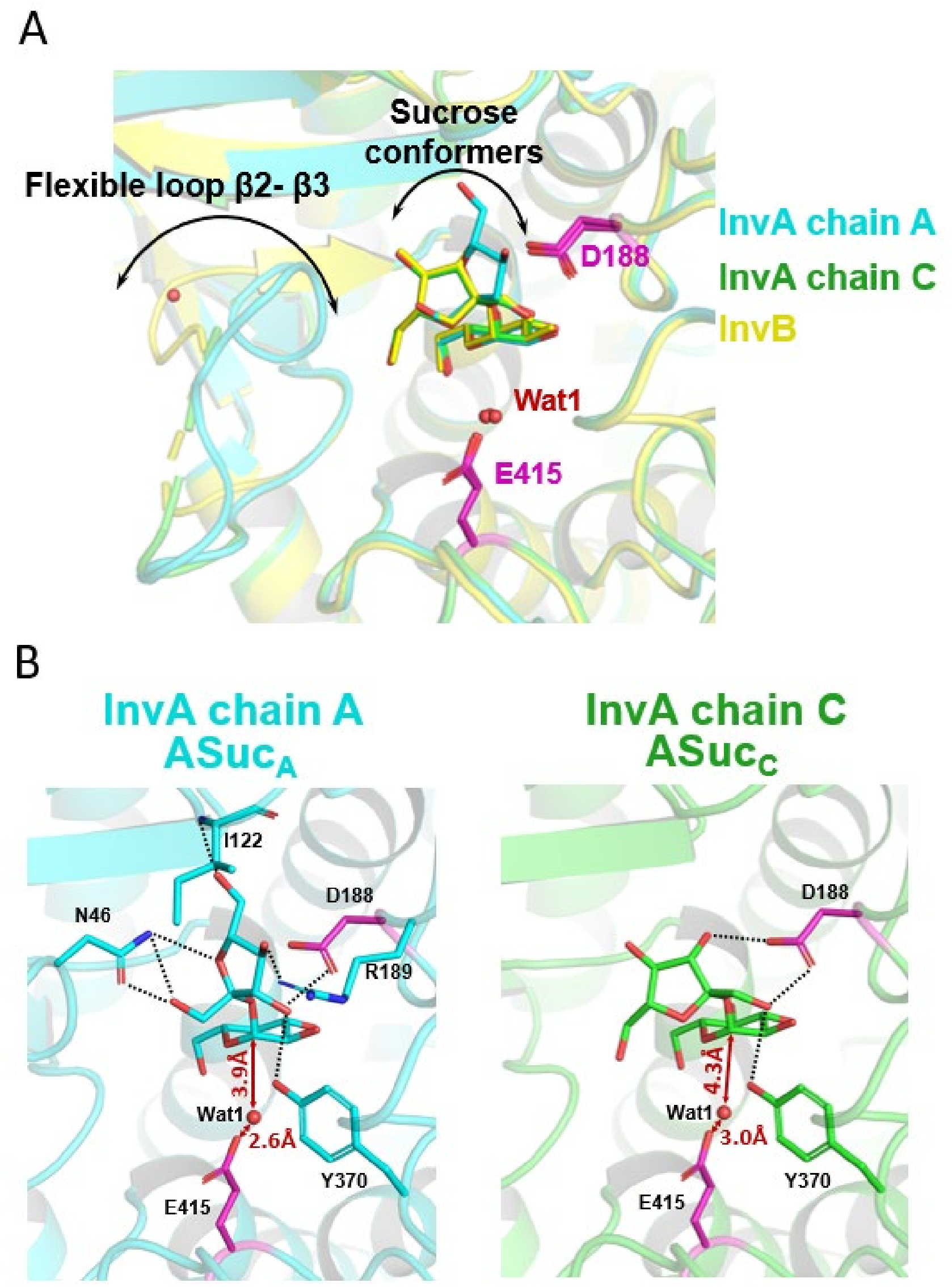
**A**. A view of the overlaid active sites of InvA chain A, chain C (PDB: 5GOP) and InvB chain B (PDB: 5Z74) with sucrose molecules. The catalytic glutamic acid and aspartic acid residues are colored with magenta. The presumed nucleophilic water molecule Wat1 [9] is designated as a red sphere. **B**. Catalytic sites of InvA chain A and chain C, presented separately. Note the increased distances from catalytic E415 to Wat1 and from Wat1 to C1 atom of glucose residue in the case of ASuc_C_ sucrose conformation compared to ASuc_A_ sucrose conformation.

## References

[1] D.M. Braun, L. Wang, Y.-L. Ruan, Understanding and manipulating sucrose phloem loading, unloading, metabolism, and signalling to enhance crop yield and food security, J. Exp. Bot. 65 (2014) 1713–1735. 10.1093/jxb/ert416.

[2] D.H.P. Barratt, P. Derbyshire, K. Findlay, M. Pike, N. Wellner, J. Lunn, R. Feil, C. Simpson, A.J. Maule, A.M. Smith, Normal growth of *Arabidopsis* requires cytosolic invertase but not sucrose synthase, Proc. Natl. Acad. Sci. 106 (2009) 13124–13129. 10.1073/pnas.0900689106.

[3] J. Liu, L. Pan, Y. Cheng, M. Ruan, Q. Ye, R. Wang, Z. Yao, G. Zhou, C. Liu, H. Wan, Evolution and functional roles of neutral/alkaline invertases in plant growth, development, and stress response, Plant Physiol. Biochem. 225 (2025) 110011. 10.1016/j.plaphy.2025.110011.

[4] H. Wan, L. Wu, Y. Yang, G. Zhou, Y.-L. Ruan, Evolution of Sucrose Metabolism: The Dichotomy of Invertases and Beyond, Trends Plant Sci. 23 (2018) 163–177. 10.1016/j.tplants.2017.11.001.

[5] E. Jiménez-Ortega, J. Sanz-Aparicio, Oligomeric Structure of Yeast and Other Invertases Governs Specificity, in: J.R. Harris, J. Marles-Wright (Eds.), Macromol. Protein Complexes V Struct. Funct., Springer International Publishing, Cham, 2024: pp. 503–530. 10.1007/978-3-031-58843-3_19.

[6] H. Wan, Y. Zhang, L. Wu, G. Zhou, L. Pan, A.R. Fernie, Y.-L. Ruan, Evolution of cytosolic and organellar invertases empowered the colonization and thriving of land plants, Plant Physiol. 193 (2023) 1227–1243. 10.1093/plphys/kiad401.

[7] X. Ji, W. Van den Ende, A. Van Laere, S. Cheng, J. Bennett, Structure, Evolution, and Expression of the Two Invertase Gene Families of Rice, J. Mol. Evol. 60 (2005) 615–634. 10.1007/s00239-004-0242-1.

[8] J. Xie, H.-X. Hu, K. Cai, L.-Y. Xia, F. Yang, Y.-L. Jiang, Y. Chen, C.-Z. Zhou, Structural and enzymatic analyses of Anabaena heterocyst-specific alkaline invertase InvB, FEBS Lett. 592 (2018) 1589–1601. 10.1002/1873-3468.13041.

[9] J. Xie, K. Cai, H.-X. Hu, Y.-L. Jiang, F. Yang, P.-F. Hu, D.-D. Cao, W.-F. Li, Y. Chen, C.-Z. Zhou, Structural Analysis of the Catalytic Mechanism and Substrate Specificity of Anabaena Alkaline Invertase InvA Reveals a Novel Glucosidase, J. Biol. Chem. 291 (2016) 25667–25677. 10.1074/jbc.M116.759290.

[10] Ł.P. Tarkowski, V.G. Tsirkone, E.M. Osipov, S. Beelen, W. Lammens, R. Vergauwen, W. Van den Ende, S.V. Strelkov, Crystal structure of Arabidopsis thaliana neutral invertase 2, Acta Crystallogr. Sect. F 76 (2020) 152–157. 10.1107/S2053230X2000179X.

[11] Y. Fan, C. Mo, C. Wang, J. Xing, Y. Zhang, N. Sun, Q. Xie, Y. Yao, K. Liu, X. Yang, X. Liu, J. Tao, Y. Fang, X. Xiao, Z. Zhao, X. Zhou, X. Tian, H. Deng, J. Liu, Z. Ming, J. Wang, C. Tang, A conserved hexapeptide switch controls autoinhibition of plant cytosolic invertases, Nat. Plants 12 (2026) 1830–1845. 10.1038/s41477-026-02383-9.

[12] J. Gao, P.J.M. van Kleeff, C. Oecking, K.W. Li, A. Erban, J. Kopka, D.K. Hincha, A.H. de Boer, Light modulated activity of root alkaline/neutral invertase involves the interaction with 14-3-3 proteins, Plant J. 80 (2014) 785–796. 10.1111/tpj.12677.

[13] A. Aitken, 14-3-3 proteins: A historic overview, Semin. Cancer Biol. 16 (2006) 162–172. 10.1016/j.semcancer.2006.03.005.

[14] Y. Huang, W. Wang, H. Yu, J. Peng, Z. Hu, L. Chen, The role of 14-3-3 proteins in plant growth and response to abiotic stress, Plant Cell Rep. 41 (2022) 833–852. 10.1007/s00299-021-02803-4.

[15] I.A. Sedlov, N.N. Sluchanko, The Big, Mysterious World of Plant 14-3-3 Proteins, Biochem. Mosc. 90 (2025) S1–S35. 10.1134/S0006297924603319.

[16] X. Zhao, F. Li, K. Li, The 14-3-3 proteins: regulators of plant metabolism and stress responses, Plant Biol. 23 (2021) 531–539. 10.1111/plb.13268.

[17] N. Nikonorova, L. Van den Broeck, S. Zhu, B. van de Cotte, M. Dubois, K. Gevaert, D. Inzé, I. De Smet, Early mannitol-triggered changes in the Arabidopsis leaf (phospho)proteome reveal growth regulators, J. Exp. Bot. 69 (2018) 4591–4607. 10.1093/jxb/ery261.

[18] R.A. Sharrock, T. Clack, Patterns of Expression and Normalized Levels of the Five Arabidopsis Phytochromes, Plant Physiol. (2002). 10.1104/pp.005389.

[19] B. Heinemann, P. Künzler, H. Eubel, H.-P. Braun, T.M. Hildebrandt, Estimating the number of protein molecules in a plant cell: protein and amino acid homeostasis during drought, Plant Physiol. 185 (2021) 385–404. 10.1093/plphys/kiaa050.

[20] Q. Huang, D. Szklarczyk, J. Oehninger, C. von Mering, PaxDb v6.0: reprocessed, LLM-selected, curated protein abundance data across organisms, Nucleic Acids Res. 54 (2026) D427–D439. 10.1093/nar/gkaf1066.

[21] H. Ko, M. Kang, M.-J. Kim, J. Yi, J. Kang, J.-H. Bae, J.-H. Sohn, B.H. Sung, A novel protein fusion partner, carbohydrate-binding module family 66, to enhance heterologous protein expression in Escherichia coli, Microb. Cell Factories 20 (2021) 232. 10.1186/s12934-021-01725-w.

[22] X. Qi, Z. Wu, J. Li, X. Mo, S. Wu, J. Chu, P. Wu, AtCYT-INV1, a neutral invertase, is involved in osmotic stress-induced inhibition on lateral root growth in Arabidopsis, Plant Mol. Biol. 64 (2007) 575–587. 10.1007/s11103-007-9177-4.

[23] R. Milo, What is the total number of protein molecules per cell volume? A call to rethink some published values, BioEssays 35 (2013) 1050–1055. 10.1002/bies.201300066.

[24] I.A. Sedlov, N.N. Sluchanko, Biochemical characterization of Selaginella 14-3-3 protein isoforms provides insights into the evolution of their phylogenetic groups, Plant Physiol. Biochem. 227 (2025) 110197. 10.1016/j.plaphy.2025.110197.

[25] I.A. Sedlov, N.N. Sluchanko, Biochemical signatures strongly demarcate phylogenetic groups of plant 14-3-3 isoforms, Plant J. 121 (2025) e70017. 10.1111/tpj.70017.

[26] J. Abramson, J. Adler, J. Dunger, R. Evans, T. Green, A. Pritzel, O. Ronneberger, L. Willmore, A.J. Ballard, J. Bambrick, S.W. Bodenstein, D.A. Evans, C.-C. Hung, M. O’Neill, D. Reiman, K. Tunyasuvunakool, Z. Wu, A. Žemgulytė, E. Arvaniti, C. Beattie, O. Bertolli, A. Bridgland, A. Cherepanov, M. Congreve, A.I. Cowen-Rivers, A. Cowie, M. Figurnov, F.B. Fuchs, H. Gladman, R. Jain, Y.A. Khan, C.M.R. Low, K. Perlin, A. Potapenko, P. Savy, S. Singh, A. Stecula, A. Thillaisundaram, C. Tong, S. Yakneen, E.D. Zhong, M. Zielinski, A. Žídek, V. Bapst, P. Kohli, M. Jaderberg, D. Hassabis, J.M. Jumper, Accurate structure prediction of biomolecular interactions with AlphaFold 3, Nature 630 (2024) 493–500. 10.1038/s41586-024-07487-w.

[27] T. Chia, D. Thorneycroft, A. Chapple, G. Messerli, J. Chen, S.C. Zeeman, S.M. Smith, A.M. Smith, A cytosolic glucosyltransferase is required for conversion of starch to sucrose in Arabidopsis leaves at night, Plant J. 37 (2004) 853–863. 10.1111/j.1365-313X.2003.02012.x.

[28] S.E. Weise, A.P.M. Weber, T.D. Sharkey, Maltose is the major form of carbon exported from the chloroplast at night, Planta 218 (2004) 474–482. 10.1007/s00425-003-1128-y.

[29] K.R. Korzekwa, N. Krishnamachary, M. Shou, A. Ogai, R.A. Parise, A.E. Rettie, F.J. Gonzalez, T.S. Tracy, Evaluation of Atypical Cytochrome P450 Kinetics with Two-Substrate Models: Evidence That Multiple Substrates Can Simultaneously Bind to Cytochrome P450 Active Sites, Biochemistry 37 (1998) 4137–4147. 10.1021/bi9715627.

[30] T. Tracy, Atypical Enzyme Kinetics: Their Effect on In Vitro-In Vivo Pharmacokinetic Predictions and Drug Interactions, Curr. Drug Metab. 4 (2003) 341–346. 10.2174/1389200033489280.

[31] L.D.S. Marquez, B.V. Cabral, F.F. Freitas, V.L. Cardoso, A. Et., Optimization of invertase immobilization by adsorption in ionic exchange resin for sucrose hydrolysis, J. Mol. Catal. B Enzym. (2008). 10.1016/j.molcatb.2007.10.018.

[32] R. Gerhardt, M. Stitt, H.W. Heldt, Subcellular Metabolite Levels in Spinach Leaves: Regulation of Sucrose Synthesis during Diurnal Alterations in Photosynthetic Partitioning, Plant Physiol. 83 (1987) 399–407. 10.1104/pp.83.2.399.

[33] T. Nägele, Metabolic regulation of subcellular sucrose cleavage inferred from quantitative analysis of metabolic functions, Quant. Plant Biol. 3 (2022) e10. 10.1017/qpb.2022.5.

[34] K.R. Korzekwa, N. Krishnamachary, M. Shou, A. Ogai, R.A. Parise, A.E. Rettie, F.J. Gonzalez, T.S. Tracy, Evaluation of Atypical Cytochrome P450 Kinetics with Two-Substrate Models: Evidence That Multiple Substrates Can Simultaneously Bind to Cytochrome P450 Active Sites, Biochemistry 37 (1998) 4137–4147. 10.1021/bi9715627.

[35] G. Erdős, Z. Dosztányi, AIUPred: combining energy estimation with deep learning for the enhanced prediction of protein disorder, Nucleic Acids Res. 52 (2024) W176–W181. 10.1093/nar/gkae385.

[36] A. Nambiar, J.M. Forsyth, S. Liu, S. Maslov, DR-BERT: A protein language model to annotate disordered regions, Structure 32 (2024) 1260–1268.e3. 10.1016/j.str.2024.04.010.

[37] C.D. Livingstone, G.J. Barton, Protein sequence alignments: a strategy for the hierarchical analysis of residue conservation, Bioinformatics 9 (1993) 745–756. 10.1093/bioinformatics/9.6.745.

[38] A.M. Waterhouse, J.B. Procter, D.M.A. Martin, M. Clamp, G.J. Barton, Jalview Version 2—a multiple sequence alignment editor and analysis workbench, Bioinformatics 25 (2009) 1189–1191. 10.1093/bioinformatics/btp033.

[39] K. Katoh, K. Misawa, K. Kuma, T. Miyata, MAFFT: a novel method for rapid multiple sequence alignment based on fast Fourier transform, Nucleic Acids Res. 30 (2002) 3059–3066. 10.1093/nar/gkf436.

[40] A. Panjkovich, D.I. Svergun, Deciphering conformational transitions of proteins by small angle X-ray scattering and normal mode analysis, Phys. Chem. Chem. Phys. 18 (2016) 5707–5719. 10.1039/c5cp04540a.

[41] D. Franke, D.I. Svergun, DAMMIF, a program for rapid ab-initio shape determination in small-angle scattering, J. Appl. Crystallogr. 42 (2009) 342–346. 10.1107/S0021889809000338.

[42] M.V. Petoukhov, D. Franke, A.V. Shkumatov, G. Tria, A.G. Kikhney, M. Gajda, C. Gorba, H.D.T. Mertens, P.V. Konarev, D.I. Svergun, New developments in the ATSAS program package for small-angle scattering data analysis, J. Appl. Crystallogr. 45 (2012) 342–350. 10.1107/S0021889812007662.

[43] G. Tria, H.D.T. Mertens, M. Kachala, D.I. Svergun, Advanced ensemble modelling of flexible macromolecules using X-ray solution scattering, IUCrJ 2 (2015) 207–217. 10.1107/S205225251500202X.

[44] D. Svergun, C. Barberato, M.H.J. Koch, CRYSOL – a Program to Evaluate X-ray Solution Scattering of Biological Macromolecules from Atomic Coordinates, J. Appl. Crystallogr. 28 (1995) 768–773. 10.1107/S0021889895007047.

[45] N. Ahsan, A.R.A. Kataya, R.S.P. Rao, K.N. Swatek, R.S. Wilson, L.J. Meyer, A. Tovar-Mendez, S. Stevenson, J. Maszkowska, G. Dobrowolska, Q. Yao, D. Xu, J.J. Thelen, Decoding Arabidopsis thaliana CPK/SnRK Superfamily Kinase Client Signaling Networks Using Peptide Library and Mass Spectrometry, Plants 13 (2024) 1481. 10.3390/plants13111481.

[46] J.Q. Chen, C.C. Black, Biochemical and immunological properties of alkaline invertase isolated from sprouting soybean hypocotyls, Arch. Biochem. Biophys. 295 (1992) 61–69. 10.1016/0003-9861(92)90488-I.

[47] C.-L. Lin, H.-C. Lin, A.-Y. Wang, H.-Y. Sung, Purification and characterization of an alkaline invertase from shoots of etiolated rice seedlings, New Phytol. 142 (1999) 427–434. 10.1046/j.1469-8137.1999.00416.x.

[48] H.A. Ross, D. McRae, H.V. Davies, Sucrolytic Enzyme Activities in Cotyledons of the Faba Bean (Developmental Changes and Purification of Alkaline Invertase), Plant Physiol. (1996). 10.1104/pp.111.1.329.

[49] H.S. Lee, A. Sturm, Purification and Characterization of Neutral and Alkaline Invertase from Carrot, Plant Physiol. 112 (1996) 1513–1522. 10.1104/pp.112.4.1513.

[50] E. Dutta, M. Patel, C. Goodman, A.L. Smith, D.M. Roberts, B.M. Binder, CINV1 and CINV2 are required for increased tolerance to diverse stresses after ethylene-pretreatment of germinating seeds, PLOS ONE 20 (2025) e0328236. 10.1371/journal.pone.0328236.

[51] L. Xiang, K. Le Roy, M.-R. Bolouri-Moghaddam, M. Vanhaecke, W. Lammens, F. Rolland, W. Van Den Ende, Exploring the neutral invertase–oxidative stress defence connection in Arabidopsis thaliana, J. Exp. Bot. 62 (2011) 3849–3862. 10.1093/jxb/err069.

[52] L. Xiang, Y. Li, F. Rolland, W. Van den Ende, Neutral invertase, hexokinase and mitochondrial ROS homeostasis: Emerging links between sugar metabolism, sugar signaling and ascorbate synthesis, Plant Signal. Behav. 6 (2011) 1567–1573. 10.4161/psb.6.10.17036.

[53] Q. Zhang, X. Wang, T. Zhao, J. Luo, X. Liu, J. Jiang, CYTOSOLIC INVERTASE2 regulates flowering and reactive oxygen species-triggered programmed cell death in tomato, Plant Physiol. 196 (2024) 1110–1125. 10.1093/plphys/kiae374.

[54] Y. Lou, J.-Y. Gou, H.-W. Xue, PIP5K9, an *Arabidopsis* Phosphatidylinositol Monophosphate Kinase, Interacts with a Cytosolic Invertase to Negatively Regulate Sugar-Mediated Root Growth, Plant Cell 19 (2007) 163–181. 10.1105/tpc.106.045658.

[55] K. Matsushita, I. Uritani, Change in Invertase Activity of Sweet Potato in Response to Wounding and Purification and Properties of Its Invertases, Plant Physiol. 54 (1974) 60–66. 10.1104/pp.54.1.60.

[56] H. Masuda, T. Takahashi, S. Sugawara, The Occurrence and Properties of Alkaline Invertase in Mature Roots of Sugar Beets, Agric. Biol. Chem. 51 (1987) 2309–2314. 10.1271/bbb1961.51.2309.

[57] B. Wielgus-Kutrowska, T. Grycuk, A. Bzowska, Part-of-the-sites binding and reactivity in the homooligomeric enzymes – facts and artifacts, Arch. Biochem. Biophys. 642 (2018) 31–45. 10.1016/j.abb.2018.01.011.

[58] P.C. Engel, K. Dalziel, Kinetic studies of glutamate dehydrogenase with glutamate and norvaline as substrates. Coenzyme activation and negative homotropic interactions in allosteric enzymes, Biochem. J. 115 (1969) 621–631. 10.1042/bj1150621.

[59] M. Li, C. Li, A. Allen, C.A. Stanley, T.J. Smith, The structure and allosteric regulation of glutamate dehydrogenase, Neurochem. Int. 59 (2011) 445–455. 10.1016/j.neuint.2010.10.017.

[60] S. Orhanović, M. Pavela-Vrančič, Dimer asymmetry and the catalytic cycle of alkaline phosphatase from Escherichia coli, Eur. J. Biochem. 270 (2003) 4356–4364. 10.1046/j.1432-1033.2003.03829.x.

[61] R.D. Waight, P. Leff, W.G. Bardsley, Steady-state kinetic studies of the negative co-operativity and flip-flop mechanism for Escherichia coli alkaline phosphatase, Biochem. J. 167 (1977) 787–798. 10.1042/bj1670787.

[62] J.P. Singh, Y. Li, Y.-Y. Chen, S.-T.D. Hsu, R. Page, W. Peti, T.-C. Meng, The catalytic activity of TCPTP is auto-regulated by its intrinsically disordered tail and activated by Integrin alpha-1, Nat. Commun. 13 (2022) 94. 10.1038/s41467-021-27633-6.

[63] T. Obsil, R. Ghirlando, D.C. Klein, S. Ganguly, F. Dyda, Crystal Structure of the 14-3-3ζ:Serotonin N-Acetyltransferase Complex: A Role for Scaffolding in Enzyme Regulation, Cell 105 (2001) 257–267. 10.1016/S0092-8674(01)00316-6.

[64] O. Petrvalska, K. Honzejkova, N. Koupilova, P. Herman, V. Obsilova, T. Obsil, 14-3-3 protein inhibits CaMKK1 by blocking the kinase active site with its last two C-terminal helices, Protein Sci. 32 (2023) e4805. 10.1002/pro.4805.

[65] K. Taoka, I. Ohki, H. Tsuji, K. Furuita, K. Hayashi, T. Yanase, M. Yamaguchi, C. Nakashima, Y.A. Purwestri, S. Tamaki, Y. Ogaki, C. Shimada, A. Nakagawa, C. Kojima, K. Shimamoto, 14-3-3 proteins act as intracellular receptors for rice Hd3a florigen, Nature 476 (2011) 332–335. 10.1038/nature10272.

[66] S.J. Conn, B. Hocking, M. Dayod, B. Xu, A. Athman, S. Henderson, L. Aukett, V. Conn, M.K. Shearer, S. Fuentes, S.D. Tyerman, M. Gilliham, Protocol: optimising hydroponic growth systems for nutritional and physiological analysis of Arabidopsis thaliana and other plants, Plant Methods 9 (2013) 4. 10.1186/1746-4811-9-4.

[67] A.A. Kapitonova, K.V. Perfilova, R.B. Cooley, N.N. Sluchanko, Phosphorylation Code of Human Nucleophosmin Includes Four Cryptic Sites for Hierarchical Binding of 14-3-3 Proteins, J. Mol. Biol. 436 (2024) 168592. 10.1016/j.jmb.2024.168592.

[68] M.C. Schaub, S.V. Perry, The relaxing protein system of striated muscle. Resolution of the troponin complex into inhibitory and calcium ion-sensitizing factors and their relationship to tropomyosin, Biochem. J. 115 (1969) 993–1004. 10.1042/bj1150993.

[69] D. Franke, M.V. Petoukhov, P.V. Konarev, A. Panjkovich, A. Tuukkanen, H.D.T. Mertens, A.G. Kikhney, N.R. Hajizadeh, J.M. Franklin, C.M. Jeffries, D.I. Svergun, ATSAS 2.8: a comprehensive data analysis suite for small-angle scattering from macromolecular solutions, J. Appl. Crystallogr. 50 (2017) 1212–1225. 10.1107/S1600576717007786.

[70] K. Manalastas-Cantos, P.V. Konarev, N.R. Hajizadeh, A.G. Kikhney, M.V. Petoukhov, D.S. Molodenskiy, A. Panjkovich, H.D.T. Mertens, A. Gruzinov, C. Borges, C.M. Jeffries, D.I. Svergun, D. Franke, ATSAS 3.0: expanded functionality and new tools for small-angle scattering data analysis, J. Appl. Crystallogr. 54 (2021) 343–355. 10.1107/S1600576720013412.

[71] S. Lin, C. Wang, J. Zhou, Y. Shi, C. Ruan, Y. Tu, L. Yao, D. Peng, Y. Xue, EPSD: a well-annotated data resource of protein phosphorylation sites in eukaryotes, Brief. Bioinform. 22 (2021) 298–307. 10.1093/bib/bbz169.

